# The body as a network, rhythm as the principle: a FREQ-NESS analysis of human movement

**DOI:** 10.64898/2026.11.25.768363

**Authors:** M. Rosso, F. Bigand, P.E. Keller, P. Toiviainen, P. Vuust, G. Novembre, L. Bonetti

## Abstract

Humans spontaneously move together to rhythm, yet how the body organizes its movements is poorly understood and determining which aspects of this organization support interpersonal coordination requires state-of-the-art analysis methods. By applying for the first time Frequency-resolved Network Estimation via Source Separation (FREQ-NESS) to movement data, we reveal a rhythmic architecture of human movement and show how it shapes coordination between individuals. Using full-body motion capture from dancing dyads, we identify a small set of frequency-specific bodily networks whose organization follows a harmonic hierarchy centred on the musical beat. These networks exhibit distinct spatial configurations, revealing how different rhythmic timescales recruit different patterns of bodily movement. Crucially, not all rhythmic networks contribute equally to interpersonal coordination. The beat emerges as a prominent timescale at which bodily organization and social coordination converge. Shared music primarily enhances the temporal alignment of movement dynamics, whereas visual contact additionally promotes similarity in the bodily configurations expressed by partners, with particularly clear effects at the beat. Together, these findings suggest that interpersonal coordination does not arise from rhythmic movement indiscriminately, but from the engagement of specific rhythmic modes within a structured bodily system. By linking the organization of individual movement to coordination between people, our findings establish a framework for understanding how rhythm connects bodily dynamics and social interaction.

## Introduction

Human movement is one of the most complex and tightly organized forms of biological behaviour. What appears as a continuous flow of motion is in fact generated through the coordinated interaction of multiple body segments evolving across space and time ^1,2^. Despite the high dimensionality of the human body, movement unfolds in highly structured and reproducible ways, allowing individuals to maintain stable patterns of action across contexts ranging from locomotion ^3^ to dance ^4–6^ and social interaction ^7^. A central challenge in understanding bodily coordination is therefore to explain how coherent movement organization emerges from such a complex system of interacting degrees of freedom ^8^.

A large body of theoretical and empirical work suggests that rhythm constitutes a fundamental organizing principle underlying human movement. Within dynamical systems accounts of action and perception, coordinated behaviour emerges through coupling dynamics linking neural, biomechanical, and perceptual processes into temporally structured patterns ^1,9–11^. Rather than controlling each degree of freedom independently, the body self-organizes into coordinated movement synergies that stabilize behaviour over time ^12^. In this framework, rhythm is not merely a temporal property of movement, but a principle through which bodily organization itself unfolds across multiple timescales ^13–16^. Human movement can therefore be understood as the expression of interacting rhythmic processes distributed across the body, whose coordination gives rise to structured patterns of action.

Importantly, such rhythmic organization becomes particularly relevant in social interaction, where the coordination of oscillatory dynamics extends beyond the individual body ^7^. Across cultures, humans spontaneously move together to rhythm in contexts ranging from dance and ritual to collective celebration and musical performance ^17^. A substantial literature supports the idea that such interpersonal coordination relies on the same dynamical principles governing individual motor behaviour, including entrainment, synchronization, and multiscale coupling between perception and action ^7,18–23^. In these contexts, rhythmic structure provides a shared temporal scaffold through which multiple individuals can align and stabilize their movements over time.

Despite this, two fundamental questions remain unresolved. First, how is human movement organized across rhythmic timescales? Second, which aspects of this organization support interpersonal coordination? While previous research has demonstrated that movement and social synchronization are intrinsically rhythmic phenomena, it remains unclear whether full-body movement is organized into distinct bodily networks operating at specific rhythmic frequencies, and which of these networks contribute to social interaction.

Addressing these questions requires methodological approaches capable of preserving the richness of naturalistic movement while directly characterizing its multiscale rhythmic organization. However, most existing approaches simplify movement by reducing it to a limited set of variables or by constraining behaviour to highly controlled paradigms such as finger-tapping (e.g., ^23–25^). Even when full-body movement is taken into account, current dimensionality-reduction approaches such as principal component analysis (PCA) ^26^ decompose movement according to covariance-maximization criteria. Although these approaches have successfully identified biomechanically meaningful movement components and revealed their rhythmic properties ^4,6,27^, the components explaining the greatest proportion of kinematic variance are not necessarily those most relevant to a specific behavioural phenomenon ^28,29^. Moreover, because rhythmic structure is not explicitly incorporated into the decomposition criterion, the resulting components must be characterized in terms of their frequency content a posteriori. This distinction becomes particularly consequential when the goal is to identify the rhythmic processes underlying movement across multiple timescales and their contribution to coordinated behaviour. Therefore, current frameworks remain limited in their ability to directly characterize the latent rhythmic architecture of bodily coordination and to determine how different rhythmic layers contribute to interpersonal interaction.

Dance provides a particularly powerful context in which to address these questions, especially when performed with others and accompanied by music. By combining full-body movement, externally provided musical rhythm, and real-time social interaction, it offers a naturalistic model for studying how rhythmic processes organize bodily dynamics across individuals ^4–6,30–33^. In particular, dancing to music requires individuals to coordinate movement both with an external rhythmic stimulus and with each other, thereby creating a multiscale system of bodily and interpersonal coupling ^6,34^. Such contexts make it possible to investigate not only how movement is intrinsically organized, but also how specific rhythmic layers within the bodily organization are selectively recruited during social coordination.

The present study addresses these questions using full-body motion-capture recordings from dyads dancing under conditions that independently manipulate shared musical structure and visual coupling as two principal sources of interpersonal coordination, using an openly available dataset ^6^. Specifically, participants listened either to the same song or to different songs differing in tempo, while visual contact between partners was either enabled or occluded, yielding four experimental conditions (see *Figure 1a*). In order to characterize the latent rhythmic organization of movement, we develop a new application of FREQ-NESS (Frequency-Resolved Network Estimation via Source Separation), a multivariate framework originally developed for frequency-specific brain network analysis ^35^. FREQ-NESS leverages generalized eigendecomposition (GED) to isolate frequency-specific components from multivariate data according to their dominant rhythmic structure ^36–41^. Applied here for the first time to motion-capture recordings, this approach is designed to yield a compact set of oscillatory bodily networks, each defined by a characteristic spatial activation pattern and an associated activation time series. Crucially, this framework allows movement to be decomposed in principle according to its rhythmic organization, enabling the characterization of a body-network landscape describing how bodily dynamics are distributed across frequencies and spatial configurations.

**Figure 1.**
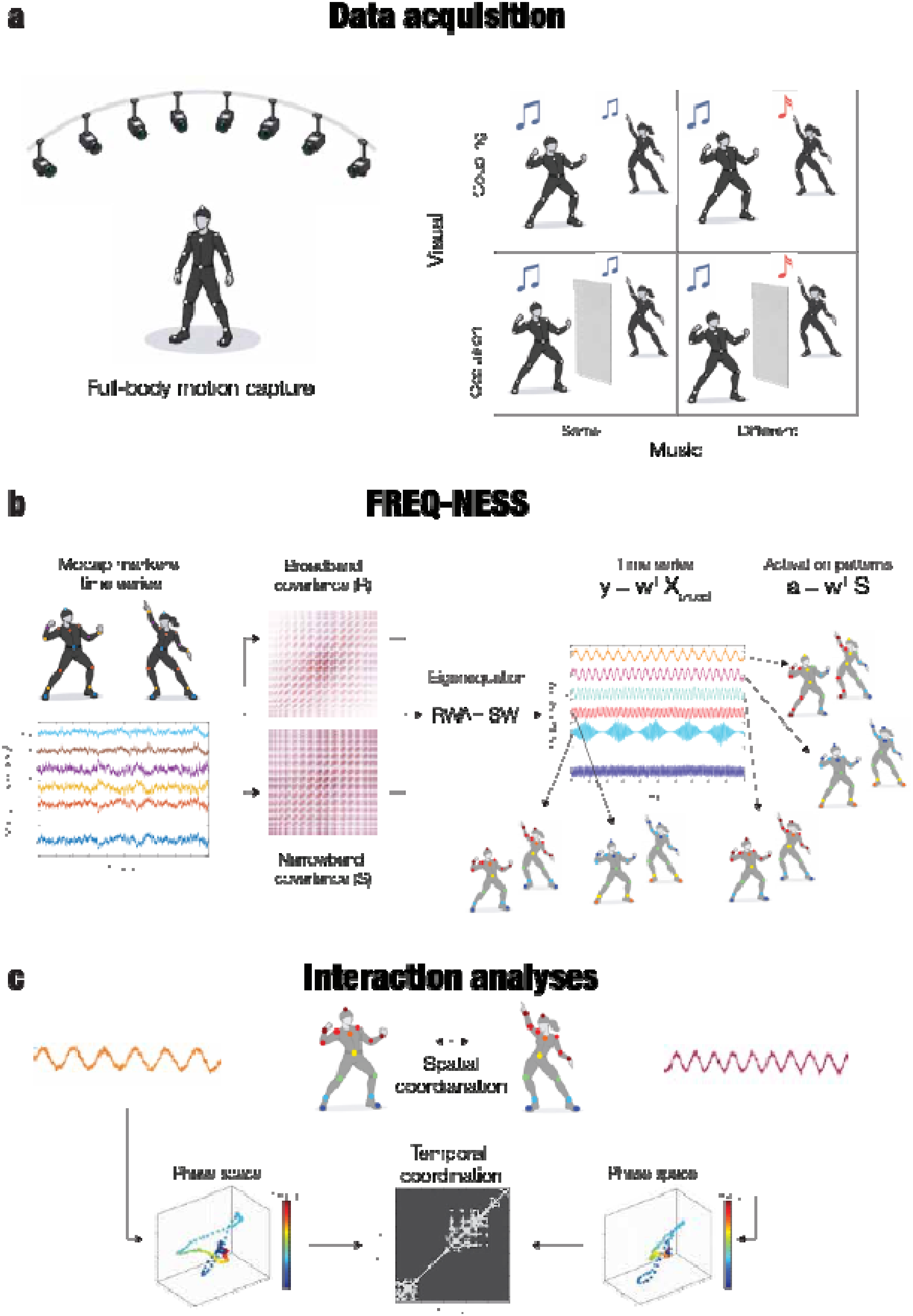
Frequency-resolved characterization of body networks and interpersonal coordination. **(a) Data acquisition.** Full-body kinematics were recorded from dyads of participants who were free to move to music without being explicitly required to dance. Participants moved under four conditions obtained by crossing shared musical input (same versus different music) with visual coupling (visual contact versus visual occlusion) ^6^. By independently manipulating whether participants listened to the same or different musical input and their visual access to the partner, the paradigm enabled the investigation of how movement organization and interpersonal coordination emerge across rhythmic timescales. **(b) FREQ-NESS.** Full-body motion-capture recordings were represented as multivariate marker trajectories and decomposed using FREQ-NESS (Frequency-Resolved Network Estimation via Source Separation). For each frequency of interest, generalized eigendecomposition contrasted frequency-specific narrowband covariance with broadband covariance to isolate body networks oscillating at that rhythmic timescale. The resulting components were characterized by an *activation time series*, describing the temporal dynamics of the network, and a *spatial activation pattern*, describing the contribution of individual body markers to the network. Repeating this procedure across frequencies yielded a frequency-resolved body-network landscape spanning multiple rhythmic timescales. **(c) Interaction analyses.** Activation time series and spatial activation patterns associated with corresponding frequency-specific body networks were extracted from each individual in the dyad. *Temporal coordination* was quantified from the activation time series by assessing the alignment of partners’ movement dynamics in reconstructed phase space, whereas *spatial coordination* was quantified from the similarity of the bodily configurations expressed by the two individuals. Together, these measures provided complementary indices of how frequency-specific body networks contribute to interpersonal coordination across rhythmic timescales.

Building on this decomposition, we then examine how these frequency-specific body networks contribute to interpersonal coordination. Specifically, we assess coordination across both temporal and spatial dimensions, quantifying how partners align the dynamics and bodily configurations associated with the dominant movement networks under different coupling conditions. In this way, the present study aims to establish a principled account of human movement organization and to determine how specific rhythmic layers of bodily dynamics support interpersonal synchronization. Previous research suggests that auditory and visual information contribute to interpersonal coordination through partially distinct mechanisms. While shared musical input provides a common temporal reference for movement synchronization ^6,22^, visual access to a partner’s movements supports interpersonal coordination through the perception of bodily motion and may additionally facilitate the recruitment of similar movement configurations ^18,34,42^.

Within this framework, we test three main predictions. First, we hypothesize that full-body movement will organize into a low-dimensional set of frequency-specific bodily networks, exhibiting a consistent organization across individuals and experimental conditions. Second, we predict that interpersonal temporal coordination will be enhanced by shared musical input and visual coupling, particularly at the musical beat ^6^ and related metric levels. Third, we hypothesize that spatial coordination will be more strongly influenced by visual contact than by shared musical input, reflecting the potential role of visual information in facilitating the recruitment of similar bodily configurations. Together, the analyses testing these hypotheses aim to establish a mechanistic framework for understanding how rhythmic bodily organization supports human social coordination across time and space.

## Results

As outlined in *Figure 1*, the results are presented in two stages of analysis. Based on full-body motion-capture recordings of dyads dancing under different experimental conditions, we first characterize the latent bodily network organization of movement using the FREQ-NESS framework. This approach decomposes the multivariate kinematic data into a set of bodily networks oscillating at specific frequencies. From this analysis, we derive two primary outputs: (i) a *body network landscape*, summarizing the relative prominence of networks across rhythmic timescales, and (ii) *spatial activation patterns*, describing how each network is expressed as a coordinated bodily synergy oscillating along the three spatial dimensions. In the second stage, we examine how these frequency-specific body networks contribute to dyadic interaction. Focusing on the dominant networks identified through the decomposition, we quantify *temporal* and *spatial coordination* across partners.

Together, this approach provides a frequency-resolved, network-based account of how human movement is structured and coordinated in dyadic dance, linking the latent organization of bodily dynamics to their role in supporting interpersonal synchronization.

### FREQ-NESS analysis of bodily networks

#### Bodily network landscape

We first examined how bodily dynamics are distributed across rhythmic timescales, by quantifying the relative prominence of frequency-specific body networks. For each participant and experimental condition, we computed the eigenvalue spectrum across frequencies as described in the original FREQ-NESS pipeline ^35^, reflecting how strongly each network contributes to movement at a given timescale. To account for differences in musical tempo across trials, frequencies were normalized as multiples of the beat (e.g., 1 = beat frequency; 2 = 2 × beat frequency).

The grand-average network landscape (*Figure 2A*) reveals a clear and highly structured organization. Up to twice the beat frequency, the spectrum is dominated by two main components, whose prominence follows a harmonic pattern aligned with the hierarchical metric structure of the musical stimulus. In particular, the leading component reached its maximum at beat frequency and also showed local peaks at beat/2 and 2 × beat, consistent with previous evidence that rhythmic perception and sensorimotor synchronization are organized around the beat and its related metric levels ^4,5,43,44^. The broad harmonic organization was similar across conditions (see *Supplementary Figure 1*), although the metric-prominence analysis detected a significant Visual contact effect at beat/4 (see *Supplementary Figure 17*). These comparisons indicate broadly similar organization across conditions, suggesting a robust harmonic structure underlying the movement synergies.

**Figure 2.**
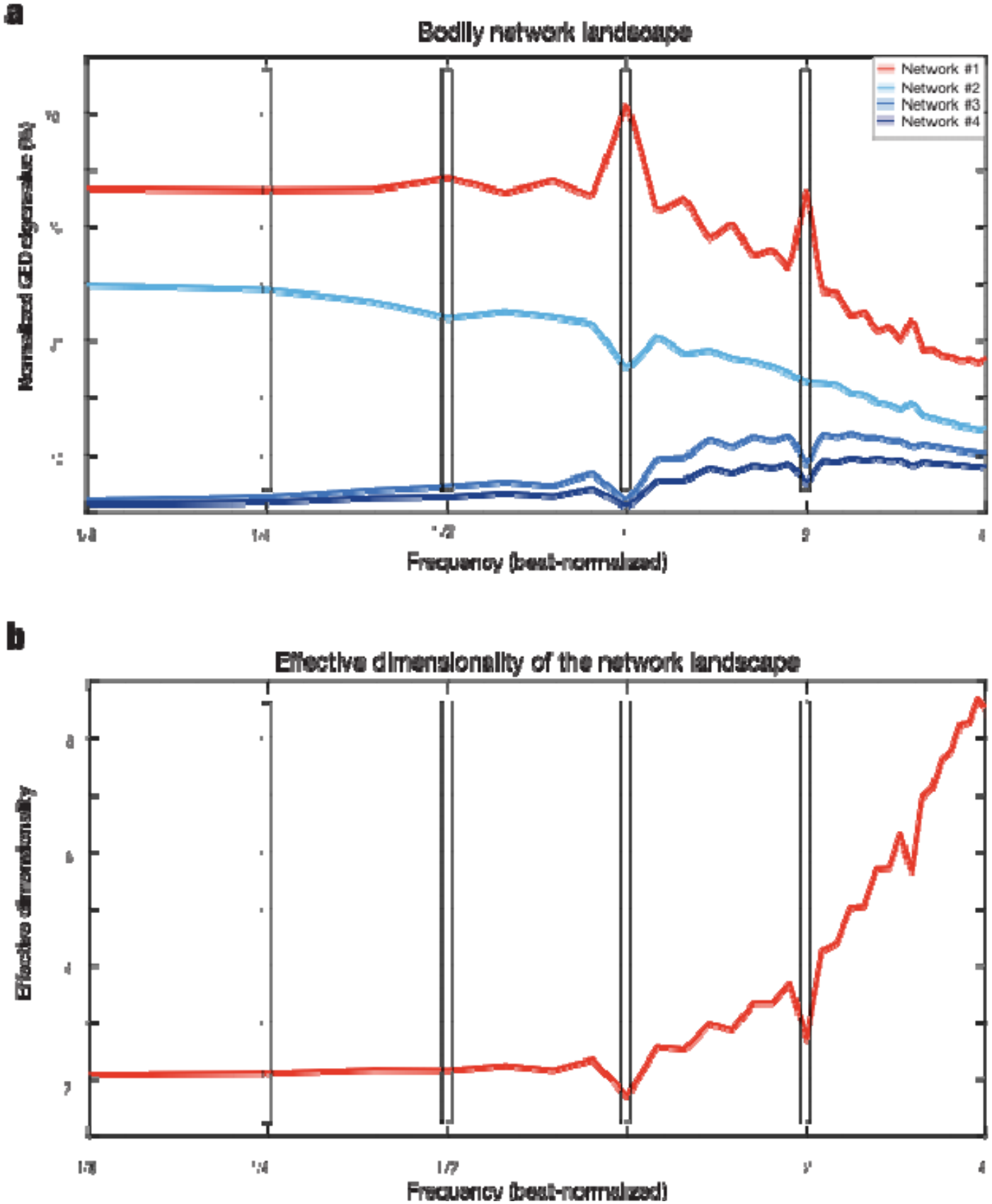
Frequency-resolved organization of bodily networks. **(a) Bodily network landscape.** Frequency-resolved network landscape obtained from the FREQ-NESS decomposition of full-body motion-capture recordings. Curves represent the relative prominence of the first four body networks across beat-normalized frequencies, expressed as percentages of the normalized GED eigenspectrum. Shading denotes ±SEM across dyads. While GED was computed for a range of frequencies sampled at beat/8 intervals, vertical bars highlight the metric levels of primary interest. Bodily dynamics exhibit a harmonic organization centered on beat-related timescales (highlighted with bars), with the first two networks accounting for the majority of the normalized eigenspectrum. Frequencies are expressed relative to the musical beat to enable comparison across trials with different tempi. Given the high consistency across experimental conditions, the network landscape shown here represents the grand average across conditions. For the landscape of each experimental condition, see *Supplementary Figure 1*. **(b) Effective dimensionality of the network landscape.** Entropy-based estimate of effective dimensionality computed from the eigenspectrum across beat-normalized frequencies. Mean effective dimensionality ranged from 1.71 to 2.71 across the four metric levels, indicating a compact eigenspectrum. The global minimum corresponds to the beat level.

To assess the dimensionality of the frequency-specific bodily network organization and guide the selection of components for subsequent analyses, we estimated the effective dimensionality of the eigenspectrum using Rényi entropy ^5,45–47^. This unbiased metric consistently indicated a low-dimensional structure across the hierarchical levels of interest (*Figure 2B*), supporting a compact representation of the eigenspectrum at the dominant frequencies ^45^, while lower-ranked components account for smaller normalized eigenvalue contributions. Across three of the four metric levels of interest, the first two components accounted for more than 90% of the normalized eigenspectrum (beat/4: 95.5%; beat/2: 92.7%; beat: 97.0%), whereas at the beat × 2 level they accounted for 79.9%. Thus, depending on the threshold adopted by standard PCA retention rules (e.g., 90% ^48,49^ versus 95% ^6^), one might retain either two or three components. In contrast, the Rényi entropy estimate converged consistently on a two-component solution across metric levels. Based on this unbiased dimensionality assessment, subsequent analyses focused on the first two components.

Together, these results indicate that, whether in interaction with another person or not, human movement consistently organizes into a small number of frequency-specific networks whose prominence follows a harmonic structure over beat-normalized frequencies, anchored to the beat as a fundamental reference timescale.

#### Spatial activation patterns of the bodily networks

Having established that bodily dynamics are organized into a small number of frequency-specific networks, we next examined how these networks are expressed across the body. For each frequency of interest, we computed the spatial activation patterns of the first two components, yielding a map of how rhythmic activity is distributed across body segments and spatial dimensions.

Each activation pattern provides an operational definition of a movement synergy ^10^, capturing how positional motion-capture markers jointly contribute to a given rhythmic movement component along the X, Y, and Z axes. Because group activation maps were computed from absolute values of the signed coefficients to account for the sign-indeterminacy of the eigenvectors ^37^, coefficients reflect the magnitude of each marker’s contribution to rhythmic movement along each spatial axis, rather than its signed direction.

As shown in *Figure 3*, these networks exhibit distinct and frequency-dependent spatial organizations. At the beat and beat*2 levels, rhythmic activity is primarily expressed along the vertical axis (Z), consistent with bouncing movements that align with the main pulse of the music. At the beat/4 level, activity is predominantly organized along the horizontal axis (X), reflecting slower lateral displacements. Notably, these frequency-specific spatial patterns are consistent with the principal movements (PMs) identified in a previous PCA-based analysis of the same dataset, particularly the vertical bouncing movement (PM10) at the beat level and lateral movements (PM1, PM11–13) at the beat/4 level ^6^.

**Figure 3.**
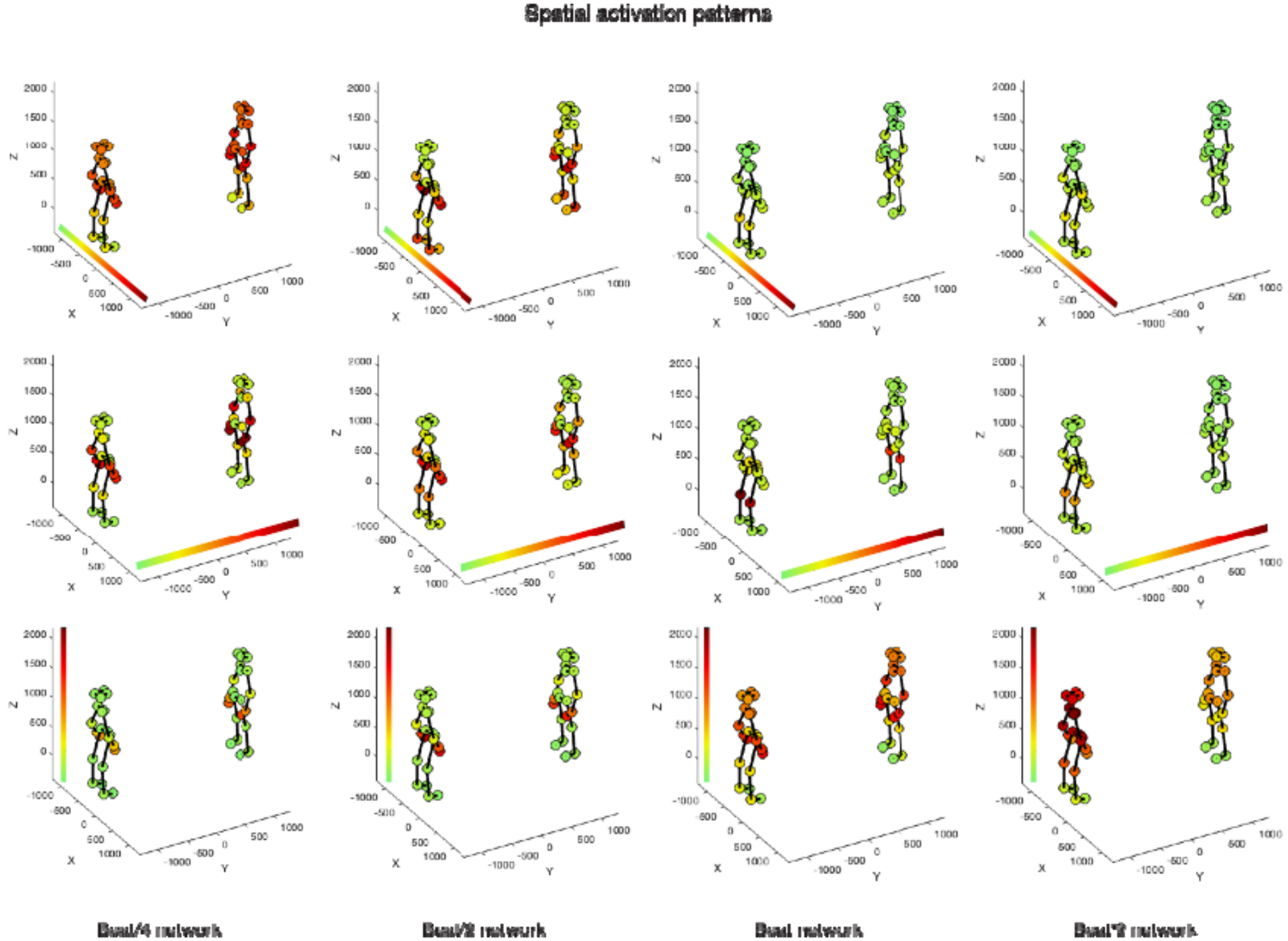
Spatial activation patterns. Spatial activation patterns associated with the first body networks at the metric levels of interest (beat/4, beat/2, beat, and beat×2), averaged across participants, trials, and conditions. Activation patterns were obtained by projecting the GED spatial filters onto the covariance structure of the narrowband signal and visualized on the full-body marker configuration. Color gradient represents the normalized absolute magnitude of marker contributions to each network, ranging from 0 (green, minimum activation) to 1 (dark red, maximum activation), along the lateral (X, top row), forward–backward (Y, middle row), and vertical (Z, bottom row) axes. Distinct rhythmic timescales are associated with distinct bodily configurations, revealing a systematic mapping between temporal and spatial organization of movement. For the spatial activation patterns associated with secondary and lower-ranking networks, see *Supplementary Figures 3–6*.

**Figure 4.**
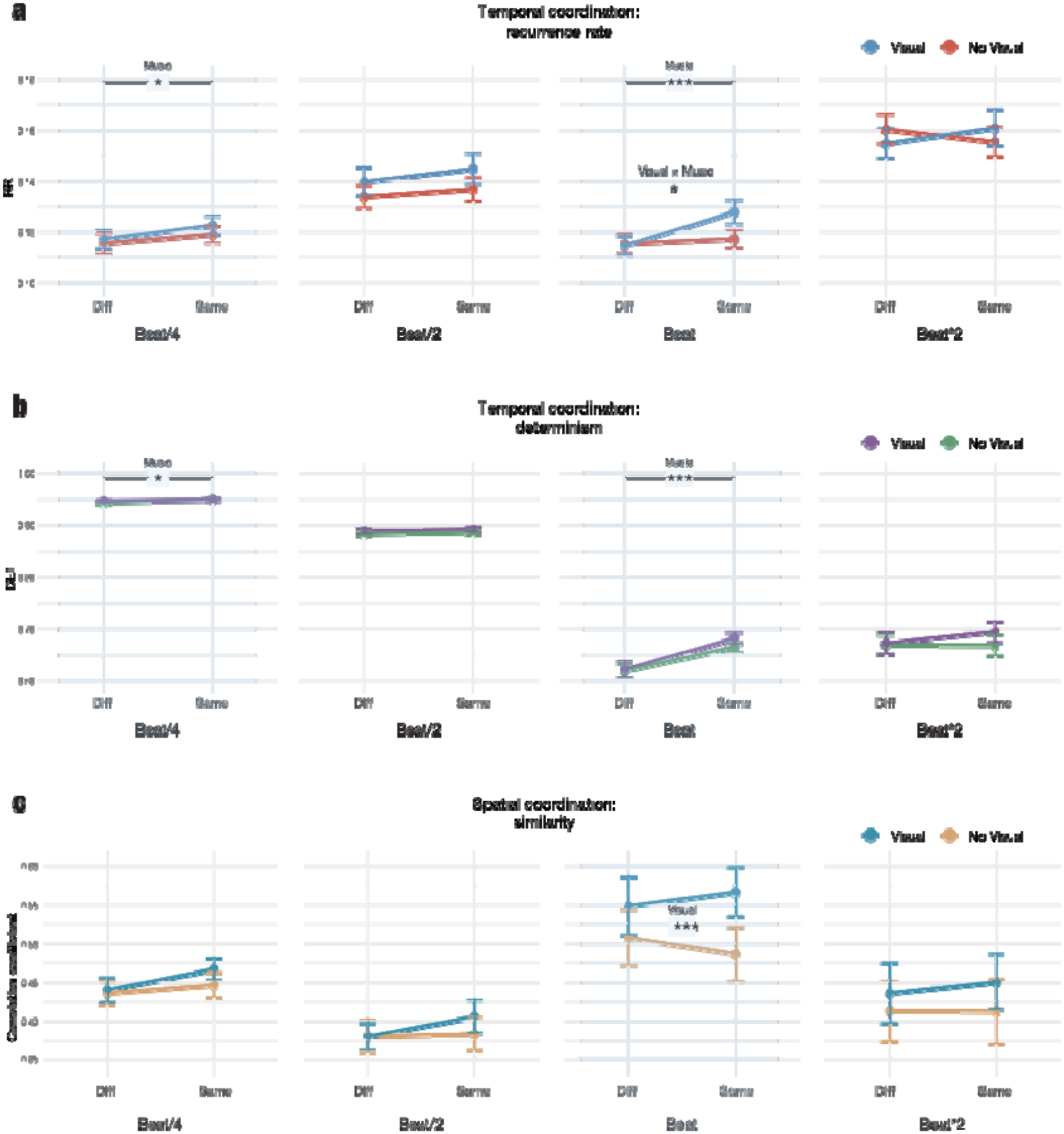
Dyadic interaction analyses. **(a) Temporal coordination: recurrence rate.** Recurrence rate (RR) computed from the activation time series of the first body network across metric levels (beat/4, beat/2, beat, and beat×2) and experimental conditions. RR quantifies the recurrence of shared dynamical states between partners, providing an index of temporal coordination. Shared musical input enhanced temporal coordination at beat/4 and beat levels, and a Visual × Music interaction passed correction at beat, with the largest mean RR when shared music and visual contact coincided. **(b) Temporal coordination: determinism.** Determinism (DET) computed from the same joint recurrence matrices, quantifying the proportion of recurrent points forming diagonal lines of at least two consecutive states. Shared musical input increased DET at beat/4 and beat levels. **(c) Spatial coordination: similarity.** Spatial similarity computed from the spatial activation patterns of the first body network (component #1) across metric levels and experimental conditions. Spatial similarity quantifies the extent to which partners recruited comparable bodily configurations at a given rhythmic timescale. The visual-contact follow-up passed correction only at beat, whereas shared musical input did not reliably modulate spatial similarity. Points represent group means and error bars denote ± SEM across dyads. Translucent light-blue shading highlights metric levels with at least one statistically significant effect for the corresponding outcome. Labels identify the significant effects, with asterisks indicating Bonferroni-corrected significance across the four metric levels (* p < .05; *** p < .001). Results are shown for the dominant body network (component #1). Corresponding analyses for the secondary body network (component #2), including temporal coordination and spatial similarity, are reported in *Supplementary Figures 14–16*.

At the intermediate beat/2 level, oscillatory activity along the forward–backward axis (Y) emerges alongside the lateral (X) and vertical (Z) directions, indicating a regime in which multiple spatial dimensions contribute jointly to the coordination pattern. More generally, movement along the forward–backward axis tends to accompany the dominant direction of movement at each metric level, suggesting that the identified rhythmic synergies involve coordinated displacements across multiple spatial dimensions. For example, vertical bouncing involves forward–backward displacements associated with knee flexion–extension, while lateral swaying is accompanied by compensatory movements of the arms and trunk. These observations suggest that frequency-specific bodily networks capture multidimensional movement patterns rather than oscillations confined to a single spatial axis.

A more detailed description of how specific body segments contribute to each spatial activation pattern is provided in *Supplementary Figures 3–6,* including a systematic comparison between leading and lower-ranked components. Across frequencies, the second component showed partially overlapping spatial activation patterns with those of the first, with mean within-participant correlations of 0.28–0.46 across frequencies (*Supplementary Figure 10*). However, analyses presented in the following sections indicate that, for each frequency, the two components capture partially distinct network configurations, supporting their treatment as separate contributors to movement organization. In contrast, components from the third rank onward showed minimal activation, consistent with the low effective dimensionality of the network landscape.

Together, these spatial activation patterns show that rhythmic synergies are not only frequency-specific, but also systematically organized across spatial dimensions, forming a structured mapping between temporal and bodily organization. These findings provide a concrete link between the harmonic structure observed in the network landscape and the physical expression of movement across the body.

### Dyadic analyses: temporal and spatial coordination of frequency-specific body networks

Having established the frequency-specific organization of bodily networks, we next examined how these networks support coordination between individuals. Specifically, following the hypotheses outlined above, we examined whether temporal and spatial coordination between partners were modulated by shared musical input and visual contact, and whether these effects varied across metric levels.

To address this, we quantified dyadic coordination along two complementary and dissociable dimensions. Temporal coordination captures the extent to which partners’ movements evolve in a dynamically coupled manner over time, whereas spatial coordination reflects the similarity of the bodily configurations produced by the two individuals. Analyses were performed separately for the two dominant body-network components identified in the frequency-specific decomposition, with comparisons restricted to corresponding components and metric levels within each dyad.

For all dependent variables, statistical effects were assessed using linear mixed-effects models, with Metric level, Visual contact and Musical input as fixed factors and Dyad as a random intercept to account for repeated measures. Here, we report the retained inferential models and the corresponding follow-up analyses used to localize effects across metric levels.

#### Temporal coordination: recurrence-based analysis

To quantify temporal coordination between partners, we applied recurrence quantification analysis (RQA) to the activation time series of their frequency-specific body networks ^20,47,50,51^. This approach quantifies recurrence in the joint trajectory formed by the two partners in a shared phase-space and is invariant to sign reversals caused by the eigendecomposition. The analysis yielded two complementary measures: recurrence rate (RR), reflecting the prevalence of jointly recurrent states, and determinism (DET), quantifying the proportion of recurrent states forming temporally structured sequences ^50^. Both measures were evaluated across metric levels and experimental conditions, separately for the two dominant body-network components.

#### Recurrence Rate (RR)

For Component #1, RR showed a significant main effect of Metric levels, F(3, 510) = 165.17, p < .001, indicating that the strength of temporal coordination differed markedly across metric levels. Significant main effects of Musical input, F(1, 510) = 10.72, p = .00113, and Visual contact, F(1, 510) = 5.88, p = .0156, were also observed, with a Visual × Music interaction, F(1, 510) = 4.85, p = .0281; interactions involving Metric level were not significant. Thus, temporal coordination varied substantially across rhythmic timescales and was globally enhanced by both shared musical input and visual contact.

Post-hoc analyses revealed which Metric level-specific tests passed correction. At the beat/4 level, Musical input exerted a significant effect on RR, F(1, 102) = 8.10, corrected p = .02145, with higher temporal coordination observed when partners danced to the same music. At the beat level, Musical input exerted a significant main effect, F(1, 102) = 17.83, corrected p < .001, and a Visual × Music interaction was observed, F(1, 102) = 8.46, corrected p = .0179, with a larger estimated effect of shared music when visual information was available. The Visual contact main effect did not pass correction, F(1, 102) = 5.70, corrected p = .0751. No Visual contact effect and no other Visual × Music interaction passed correction at any Metric level. Reported level-specific p-values are Bonferroni-corrected across the four metric levels separately for each effect (α = .05). Together, these results indicate that shared musical input enhances temporal coordination robustly at the lowest sub-metric level (beat/4), while Musical input and Visual × Music interaction tests also passed correction at beat. At intermediate (beat/2) and supra-metric timescales, effects did not survive correction for multiple comparisons.

Component #2 also exhibited a strong dependence on metric level, F(3,510) = 82.68, p < .001, and a Musical-input effect, F(1,510) = 4.95, p = .02646. The Musical input follow-up passed correction at beat/4 (corrected p = .04401); Visual contact and all interactions were non-significant. Thus, while Musical input effects at beat/4 were present in both components, the effects at the beat level were selective for the leading one. No formal between-component contrast was fitted. Complete statistical results for RR are reported in *Supplementary Tables 2–3*.

#### Determinism (DET)

For Component #1, DET also varied strongly across metric levels, as reflected in a significant main effect of Metric level, F(3, 510) = 1111.82, p < .001. A main effect of Musical input, F(1, 510) = 15.33, p < .001, and a Music × Metric interaction, F(3, 510) = 6.86, p < .001, were found. Visual contact was not significant (p = .0961), and no other interaction reached significance. Thus, the temporal organization of recurrence, as indexed by determinism, was strongly modulated by rhythmic timescale and showed a Musical input effect that varied across metric levels.

Post-hoc analyses revealed which level-specific effects on determinism passed correction. At the beat/4 level, Musical input exerted a significant main effect on DET, F(1, 102) = 8.91, corrected p = .01417, with higher determinism observed when partners danced to the same music. The same main effect was significant at the beat level, F(1, 102) = 61.82, corrected p < .001. Visual contact did not pass correction at beat×2, F(1, 102) = 5.59, corrected p = .0798. No Visual × Music interaction passed correction at any metric level. Reported level-specific p-values are Bonferroni-corrected across the four metric levels separately for each effect (α = .05). Together, these results indicate that temporal organization of recurrence is enhanced by shared musical input at the slowest sub-metric level (beat/4), and at beat. No Visual-contact follow-up passed correction. No effects survived correction at beat/2.

Component #2 also exhibited a strong dependence on metric level, F(3, 510) = 659.52, p < .001, but neither Musical input, F(1, 510) = 2.61, p = .1069, nor Visual contact, F(1, 510) = 1.18, p = .277, reached significance. No interactions were significant. The retained follow-up tests showed Musical-input effects at beat/4 (corrected p = .01153) and beat (corrected p = .00383), with no Visual-contact effect passing correction. Complete statistical results for DET are reported in *Supplementary Tables 4–5*.

#### Spatial coordination: pattern similarity

To quantify spatial coordination between partners, we assessed the extent to which their movements engaged similar bodily configurations. This was achieved by correlating, within each dyad, the spatial activation patterns of the partners’ bodily networks at the metric levels of interest. These correlation coefficients were then used as dependent variable in a linear mixed effect model. This approach captures the degree to which two individuals engage comparable distributions of movement across body segments and spatial dimensions, independently of their temporal alignment. Spatial similarity thus reflects the alignment of whole-body movement synergies, providing a complementary perspective to temporal coordination.

For Component #1, spatial similarity differed across metric levels, as reflected in a main effect of Metric level, F(3, 510) = 20.89, p < .001. A main effect of Visual contact was also observed, F(1, 510) = 4.93, p = .0268, whereas Musical input showed no significant main effect. None of the interactions reached significance. Thus, spatial similarity was modulated by rhythmic timescale and enhanced by visual contact.

Metric-specific post-hoc analyses revealed no effects of Visual contact, Musical input, or their interaction at beat/4, beat/2, and beat*2. However, selectively at the beat level, Visual contact exerted a significant effect on spatial similarity, F(1, 102) = 22.59, corrected p < .001, whereas Musical input and the Visual × Music interaction were non-significant. These results indicate that spatial similarity is primarily structured by rhythmic timescale, with a Visual contact follow-up selectively passing correction at beat, while shared Musical input does not reliably modulate spatial similarity across metric levels.

Component #2 also exhibited a strong dependence on metric level F(3, 510) = 111.29, p < .001, and a significant main effect of Visual contact F(1, 510) = 15.47, p < .001, whereas Musical input showed no main effect and no interactions reached significance. Metric-specific follow-up analyses indicated that Visual contact was associated with higher spatial similarity at beat (corrected p = .0334) and beat×2 (corrected p < .001), whereas no effects of Musical input were observed at any metric level.

Together, these results indicate that visual coupling enhances spatial similarity across both components. Whereas Component #1 showed enhanced spatial similarity selectively at the beat level, Component #2 exhibited this effect at beat and beat×2. No Visual × Metric interaction or formal between-component contrast established a shift in timescale. In the Fisher sensitivity analysis, the component-2 effect at beat did not pass correction; the beat×2 effect remained significant (see *Supplementary Material*). Shared musical input did not reliably modulate spatial similarity in either component. Reported level-specific p-values are Bonferroni-corrected across the four metric levels separately for each effect (α = .05). Complete statistical results for spatial similarity are reported in *Supplementary Tables 6–7*.

#### Supplementary analyses

In addition to the results reported above, a series of complementary analyses were conducted to evaluate the robustness, specificity, and generalizability of the FREQ-NESS findings. These include extended statistical model comparisons, entropy-based assessments of effective dimensionality, axis-specific (X, Y, Z) decompositions of spatial activation patterns, evaluations of component sign indeterminacy and its impact on dyadic coupling measures, spatial correlations across components #1 and #2, metric prominence, beat-relative landscape similarity, and raw-versus-Fisher sensitivity of the spatial correlation analysis. All corresponding results, figures, and statistical details are reported in the *Supplementary Material*.

## Discussion

In this study, we showed that human movement is organized as a system of bodily networks driven by rhythm, which operates as a key organizing principle structuring the high-dimensional flow of motion. By applying FREQ-NESS to full-body motion-capture data from dyads dancing to music, we identified a robust harmonic organization of movement anchored to beat-related timescales, with a reduced low-dimensional set of dominant networks capturing the frequency-specific structure of bodily dynamics. In other words, human dance expresses a limited set of frequency-specific movement primitives structured around the musical beat. Building on this result, we then examined how these bodily networks map onto interpersonal coordination within dancing dyads. Specifically, we identified frequency-specific movement networks whose temporal coordination and spatial similarity between partners varied with shared music or visual contact. These networks showed characteristic spatial organizations across the body and supported distinct coordination functions across rhythmic timescales.

The first main contribution of the present study is the characterization of the latent rhythmic architecture underlying full-body movement. Rather than being distributed continuously across a large number of independent degrees of freedom, bodily dynamics were organized through a limited set of frequency-specific networks structured in a harmonic hierarchy centred on the musical beat.

Such architecture can be parsimoniously modelled as a *bodily network landscape* representing the distribution of the relative prominence of the individual networks across the frequency spectrum. As shown in *Figure 2a*, the resulting harmonic hierarchy was dominated by the beat level, where the leading component was most prominent, followed by the beat /2 sub-harmonic, the beat*2 harmonic and the beat/4 sub-harmonic. Notably, this organization emerged consistently across participants, experimental conditions, and interactive contexts, suggesting a stable latent architecture underlying movement (see *Supplementary Figure 1*).

Importantly, the effective dimensionality of the latent structure was quantified with unbiased effective-rank estimates based on the entropy of the eigenspectrum, which converged on a low-dimensional solution across metric levels (*Figure 2b*), indicating that only a small number of dominant networks are sufficient to capture the frequency-specific correlational structure of bodily dynamics. These findings indicate that movement can be understood as a low-dimensional system of rhythmic bodily networks whose relative prominence is structured around beat-related timescales.

The second major contribution is the identification of characteristic spatial signatures associated with the frequency-specific body networks. While the network landscape revealed a harmonic hierarchy organized around beat-related timescales, the corresponding *spatial activation patterns* showed that each rhythmic level is expressed through distinct and biomechanically interpretable bodily configurations.

As shown in *Figure 3*, at the beat level and twice the beat frequency, the dominant networks were primarily organized along the vertical axis, consistent with bouncing movements that express the main pulse of the music through the body. This suggests that beat-related movement is grounded in a natural vertical organization (Z-axis), linking pulse tracking to bodily dynamics that resemble locomotor and weight-transfer patterns. By contrast, the slowest sub-metric level, beat/4, was predominantly expressed along the horizontal axis (X-axis), as a lateral body sway reflecting broader lateral displacements that unfold over longer timescales. The intermediate beat/2 level showed a more distributed organization, with forward–backward dynamics emerging along the Y-axis, indicating a regime in which multiple dimensions jointly contribute to movement coordination.

Notably, the Y-axis also showed secondary co-activation alongside the dominant axes of movement, suggesting that frequency-specific synergies are not expressed through isolated spatial dimensions, but through biomechanically coordinated three-dimensional configurations. For instance, forward–backward components support vertical bouncing through knee flexion–extension, or stabilize lateral sway through compensatory arm and trunk movements. Overall, the dominant spatial organization shifted progressively from lateral (X-axis) to vertical (Z-axis) movement as rhythmic frequency increased, with intermediate frequencies recruiting additional forward–backward dynamics along the Y-axis. This further indicates that each rhythmic level recruits a distributed bodily organization, in which auxiliary spatial dimensions contribute to the stability and expression of the dominant movement pattern.

Having characterized the frequency-specific organization of individual bodily dynamics, we next examined how these networks support *interpersonal coordination*. The results showed that not all networks were socially equivalent: the beat-level network emerged as a privileged interface for coordination in both temporal and spatial domains. Although individuals naturally express multiple rhythmic layers in their movement, interpersonal coordination selectively engaged the beat-level network as the primary mode for social coupling. While dancing to the same music enhanced coordination at different metric levels, visual contact enhanced temporal and spatial coordination selectively at the beat timescale for the leading networks. Other rhythmic layers, although prominent in the multivariate structure of individual movement, did not contribute comparably to social coupling.

This role of the beat in social coordination is particularly important when considered in the broader role of rhythmic movement in the social dimension. Across cultures, people move together to rhythm in contexts ranging from dance to ritual and collective celebration ^52,53^, and synchronized movement is widely understood as a powerful mechanism for fostering social bonding ^53–55^. In these contexts, the beat serves as a shared temporal reference through which individual bodies can align with a common pulse and with one another ^22,52^. From embodied and ecological perspectives, entrainment is grounded in the coupling between rhythmic perception and rhythmic action, allowing individuals to use sensory information from music, movement, and other bodies to adjust their own motor dynamics in real time ^22,30,31,41,56–58^. The beat therefore occupies a central position: it provides a stable reference around which movement can be predicted, produced, and socially coordinated.

Yet, until now, it remained unclear how this privileged role of the beat is instantiated in the global organization of full-body movement itself. The present findings provide a frequency-resolved multivariate description by showing that the beat is not only an internally constructed perceptual representation of an external musical pulse or a cognitive reference for synchronization as shown in traditional listening or finger-tapping paradigms ^43,59^, but an anchor point around which the spatiotemporal architecture of bodily motion is organized. Crucially, this same beat-level organization was associated with interpersonal coordination, indicating that the rhythmic layer most central to the intrinsic organization of movement is also selectively engaged in social coupling. In this sense, the beat is the point at which musical structure, bodily organization, and interpersonal coordination converge.

The fundamental role of the beat is also consistent with influential multi-level accounts of social interaction, in which basic interpersonal entrainment constitutes the lowest level on top of which more complex forms of joint action are built, including action simulation, shared perception, and shared intentionality ^60^. In other words, entraining to a common pulse provides a basic mechanism through which individuals establish the temporal coupling required for coordinated action. Here, we describe beat-related activity within a broader bodily architecture of harmonic and spatial relationships. This evidence enriches ecological and embodied accounts of social interaction by showing how the basic coupling mechanisms that support coordinated action are grounded in the rhythmic organization intrinsic to the moving body.

In light of the relevance of spatial organization and of the biomechanical interpretability afforded by motion-capture data, the spatial dimension of interpersonal coordination deserves special consideration. Importantly, temporal and spatial coordination are dissociable in principle, and should therefore be dissociated analytically. One thing is to align movement dynamics in time; another is to recruit similar bodily configurations in space. For instance, two individuals may exhibit strong temporal coordination while expressing different spatial patterns, whereas similar bodily configurations may be expressed by both partners without necessarily being aligned in their temporal unfolding.

This distinction is central to the present findings. Shared musical input reliably enhanced temporal coordination, as reflected in recurrence-based measures of joint network dynamics, but did not reliably increase spatial similarity between partners. Visual contact, by contrast, interacted with shared musical input in temporal recurrence and enhanced spatial similarity at the beat, indicating that its contribution was not confined to the temporal domain. Thus, music and vision contributed to interpersonal coordination in partially distinct ways: shared music provided a common temporal scaffold that facilitated the alignment of movement dynamics, whereas visual coupling additionally promoted similarity in the spatial organization of bodily networks. These findings suggest that interpersonal coordination is not a unitary phenomenon, but encompasses distinct, albeit potentially interrelated, temporal and spatial dimensions that are differentially influenced by auditory and visual information.

Finally, with respect to the state of the art, we introduce a principled framework for decomposing full-body movement that shifts the focus from covariance maximization to rhythmic organization as the primary principle of interest. Traditional approaches, largely based on principal component analysis (PCA) ^3,4,6,27^, model movement organization in terms of biomechanical modes determined by spatial covariance, leaving open how distinct bodily configurations are organized across rhythmic timescales. While useful and intuitive for labelling movement patterns a posteriori according to visually recognizable categories such as bouncing, rocking, twisting, or swaying, these approaches assess rhythmicity only after the decomposition has already been performed. Besides being suboptimal when the aim is to identify the rhythmic processes structuring movement, their generalizability is constrained to paradigms such as dance, where movement components can be retrospectively related to an externally defined rhythmic stimulus.

This limitation is evident in the PCA-based analysis of the same dataset. Bigand et al. ^6^ decomposed full-body kinematics into 15 principal movements explaining over 95% of kinematic variance and showed that vertical bounce, labelled as PM10, was the only movement synchronized through both shared musical input and visual contact, and the only movement synchronized at the musical beat. However, despite its central functional role as a supramodal pacesetter of interpersonal coordination, bounce emerged only as the tenth principal movement, accounting for a very modest ∼1% of explained variance, rather than as a leading component of the decomposition. Importantly, a subsequent EEG analysis of the same dataset further established the functional relevance of this movement, showing that vertical bounce was the strongest predictor of neural activity associated with both movement execution and observation, despite the extremely low kinematic variance ^61^. This illustrates that, under a covariance-maximization criterion, even the most functionally relevant movement pattern can remain low-ranked in the component hierarchy and would therefore be easily missed or discarded under stricter component-retention criteria.

In contrast, FREQ-NESS targets the decomposition directly to rhythm as the underlying organizing principle of interest, rather than as a byproduct of movement. Rather than first extracting the movements that explain most variance and only subsequently asking whether they carry rhythmic or social relevance, it identifies body networks according to their frequency-specific organization from the outset. This allows functionally relevant rhythmic synergies, such as beat-level vertical movement, to emerge as central components of the bodily network landscape, even when they would not dominate according to a covariance-maximization criterion. Thus, rather than simply providing an alternative description of previously identified movement patterns, the present approach reveals a fundamental embedding of these patterns in a broader harmonic architecture of movement, structured around the beat and expressed through characteristic spatial configurations. In other words, FREQ-NESS shows that the body can be understood as a coordinated system whose richness arises from the structured interaction of rhythmic processes.

Although the present study focused on dyadic dance, this context provides a particularly powerful paradigm for investigating how rhythm organizes bodily and interpersonal dynamics. Dance combines full-body movement, externally structured rhythmic input, and real-time social interaction, making it ideally suited for characterizing the frequency-specific architecture of human motion. Nevertheless, whether the bodily network landscape identified here generalizes to non-musical forms of behaviour remains an important question for future research. Extending FREQ-NESS to contexts such as locomotion ^62,63^, collaborative action ^64^, sports ^65,66^, or spontaneous social interaction ^67^ will help determine whether rhythmic body networks constitute a general principle of human movement organization, or whether their emergence depends on the rhythmic structure of the behaviour under investigation. Furthermore, although the present analyses focused on dyads, the framework is inherently scalable to larger social configurations. Future work may therefore investigate how frequency-specific body networks support coordination in groups, ensembles, and collective behaviours involving multiple interacting individuals. To facilitate such developments, the *FREQ-NESS Mocap Toolbox* is openly available and supports analyses of individuals and across varying group sizes (https://github.com/mattiaRosso92/Mocap/tree/main/FREQNESS_Mocap_Toolbox).

Together, the present findings demonstrate that the apparent complexity of full-body movement can be understood through the structured interaction of a limited set of frequency-specific bodily networks. By revealing a stable low-dimensional rhythmic architecture, identifying its characteristic spatial organization, and showing how specific rhythmic layers support interpersonal coordination, this work establishes rhythm as a fundamental principle linking bodily organization and social interaction. More broadly, the results provide a frequency-resolved framework for investigating how coordinated behaviour emerges within and between individuals across diverse behavioural contexts and social configurations.

## Methods

### Experimental model

#### Participants

Eighty participants (54 females; mean age = 26.15 years, SD = 6.43 years; 74 right-handed) formed 40 dyads (52% female–male, 41% female–female, and 7% male–male). Only individuals without formal dance training were recruited. Sample size was determined a priori based on previous work and power analysis (minimum N = 28 dyads to detect medium-to-large effects; Cohen’s f = 0.3–0.4). Five dyads were excluded due to recording failures in the motion-capture system. All 35 remaining dyads were included here. Only original recording 32 from dyad 32, which was empty for both partners, was excluded, leaving 1,119 trials. All dyads consisted of familiar partners. Participants reported normal or corrected-to-normal vision and hearing, and no history of neurological disorders. Procedures were approved by the Comitato Etico Regionale della Liguria (794/2021 – DB id 12093) and conducted in accordance with the Declaration of Helsinki. All participants provided informed consent and received €25 compensation. The dataset analyzed in the present study is the same as that originally reported by Bigand et al. ^6^ and is openly available (see *Code and data availability statement*). The following sections briefly summarize the experimental procedures relevant to the current work, while full methodological details can be found in the original publication.

#### Design and procedure

As illustrated in *Figure 1a*, trials followed a 2 × 2 within-dyad factorial design, crossing visual contact (Coupling: Yes/No) and musical input (Music: Same/Different). Visual contact was manipulated by placing a curtain between participants. Musical input was manipulated by presenting either identical or different musical excerpts to the two participants. In the different-music condition, tempo differences were fixed at 8.5% across trials. Participants completed 32 trials, grouped into four blocks. During trials, participants stood facing each other and were allowed to move freely to the music while remaining within their marked space. Speaking and singing were not permitted.

#### Musical stimuli

Stimuli consisted of eight danceable musical excerpts (mean duration: 39.8 s, SD: 1.95 s) drawn from electronic dance music (n=4) and disco-funk (n=4) genres. All excerpts were metrically regular (4/4), lasted 20 bars, and were constructed by repeating a 4-bar loop five times gradually including four instrumental parts (drums, bass, keyboards and violin playing the vocal melody), resulting in a highly controlled rhythmic structure. Loudness was normalized across stimuli within a 1.5 LUFS range. Songs were presented binaurally via earphones, with independent audio channels for each participant, preventing them from hearing the auditory stimulus presented to their partner. Each trial consisted of a single musical excerpt flanked by brief auditory tones (494 Hz; duration 350 ms), following a beep–silence–song–silence–beep structure. Kinematic recordings were synchronized with trial start, song onset, and trial end via TTL triggers using Presentation software (Neurobehavioural Systems).

#### Data acquisition

Three-dimensional full-body kinematics were recorded using reflective motion-capture markers (n = 22 per participant; marker diameter = 14 mm). Markers were positioned on the following anatomical locations (L = left, R = right, F = front, B = back): (1) LB head, (2) LF head, (3) RF head, (4) RB head, (5) sternum, (6) L shoulder, (7) right shoulder, (8) L elbow, (9) L wrist, (10) L hand, (11) R elbow, (12) R wrist, (13) R hand, (14) pelvis, (15) L hip, (16) R hip, (17) L knee, (18) L ankle, (19) L foot, (20) R knee, (21) R ankle, and (22) R foot. An additional supplementary marker was placed asymmetrically across participants (i.e., on either the left or right thigh). This marker was used exclusively by the Nexus software to distinguish between the two participants within each dyad and was not included in subsequent analyses. Marker trajectories were recorded using an optical motion-capture system comprising eight cameras (Vicon system), with a sampling rate of 250 Hz. The cameras were arranged to capture participants from multiple viewpoints, ensuring that a minimum of six cameras could track each participant throughout the experiment, including during the no-vision trials in which a curtain separated the two individuals.

### FREQ-NESS analysis of motion-capture data

This section describes the frequency-resolved network estimation framework applied to full-body kinematic data, including preprocessing, generalized eigendecomposition (GED), component selection, extraction of spatial and temporal network features, and dyadic analyses.

#### Pre-processing

Marker trajectories were corrected for swaps/mislabels and missing samples using the Nexus labeling and gap-filling pipelines, complemented by automated correction routines and manual verification against the overhead video. As in Bigand et al. ^6^, marker trajectories were exported trial-wise and participant-wise to CSV and imported into MATLAB. For each trial, we retained the 22 markers used in the original work (excluding the supplementary thigh marker used only for participant identification in Nexus) and arranged the data into a 3D array (66 × T × 2), where rows index marker coordinates (concatenated as X/Y/Z across the 22 markers), T is the number of time points, and the third dimension indexes the two partners. Trials were assigned to the four experimental conditions based on the Visual-contact and Musical-input labels, preserving the recorded condition membership and unequal trial counts: 7/8/9/8 for dyad 13, 8/8/8/7 for dyad 32, and 8/8/8/8 for each other dyad. Finally, to support beat-relative analyses, song tempo was converted from beats per minute (BPM) to beat frequency (Hz) by dividing BPM by 60, allowing musical tempo and movement frequencies to be expressed in the same units. Movement frequencies were then expressed relative to each participant’s trial-specific beat frequency, with song identity recovered from the original recording ID for each partner.

#### Generalized Eigendecomposition (GED)

As illustrated in *Figure 1B*, GED ^37,68–70^ was applied to the 66 positional marker time series (X/Y/Z for each of 22 markers) to separate body networks moving at specific frequencies, for each individual within the dyads. Given a frequency of interest, this technique identifies the weighted combination of markers which best separates narrow oscillatory activity from broadband background activity, along all three spatial dimensions. This decomposition maximizes the contrast between frequency-specific narrowband covariance and broadband covariance in the input data ^35,36,40,41,58,71^. A major novelty of our work consists of applying the technique to a set of positional bodily markers preserving the 3D spatial information, which yields physiologically and kinematically interpretable estimations of coordination patterns, identified based on a criterion of frequency-specificity. GED was iteratively applied across a vector of frequencies defined relative to the beat frequency of the musical stimulus. The vector was defined based on the beat of the musical stimulus in every trial, including among others the following metric levels of interest: ¼, ½, ¹⁄, and ²⁄ times the beat frequency, sampled with a resolution equal to beat/8. The goal was to identify body networks moving at the rhythmic timescale of the metric levels in the musical stimulus.

The first step consisted of narrow filtering the multivariate signal, for which a wavelet kernel was designed as a Gaussian function in the frequency domain, centered at the frequency of interest with bandwidth varying as a function of frequency. For each partner, the lowest requested frequency was matched to the nearest point of a 0.1–10 Hz reference grid (0.1-Hz steps), with corresponding logarithmic width parameters from 0.01 to 1 Hz. The selected starting width was then extended logarithmically to 32 times that value across the 32 analyzed frequencies. The broadband marker data were then filtered via element-wise multiplication of the broadband spectrum and the wavelet kernel in the frequency domain. The resulting band-limited spectrum was subsequently transformed into the time domain using the inverse fast Fourier transform. The settings were based on the same framework originally introduced for frequency-resolved network estimation from neurophysiological data ^35,72–75^, adapted here to full-body kinematics.

Subsequently, the analysis was repeated for a set of frequencies spanning from one-eighth of the beat frequency up to four times the beat frequency, sampled at regular intervals equal to one-eighth of the beat frequency. This frequency vector was defined independently for each participant and trial, based on the tempo of the song being presented. For each frequency, GED identifies a set of spatial filters that optimally distinguish frequency-specific covariance from broadband covariance. Each spatial filter is defined by a vector of weights assigning a contribution to every marker, thereby describing a frequency-specific movement component. The set of eigenvectors **W** (weights) was calculated by solving the following equation:

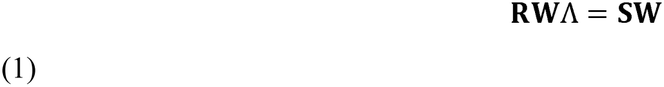

where **R** is the reference covariance matrix of the broadband signal and **S** is the covariance matrix of the narrowband signal, filtered at the frequency of interest. GED identifies the set of eigenvectors **W** associated with the eigenvalues Λ, containing the weights to best separate the signal (**S**) covariance from the reference (**R**) covariance matrix. The **S** and **R** covariance matrices were computed in one step from the mean-centered narrow and broadband marker data, respectively, dividing each cross-product by T−1, where T is the number of retained covariance samples.

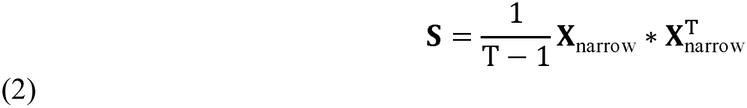

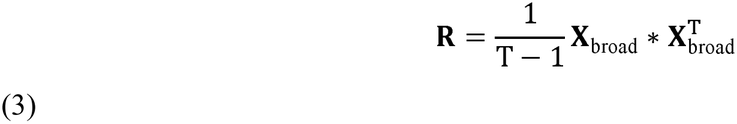

To improve numerical stability of the GED in the presence of rank deficiency, regularization was applied to both covariance matrices ^37^. The narrowband covariance matrix **S** was regularized by adding a small constant (10□□) to its diagonal. The broadband covariance matrix **R** was regularized using a shrinkage approach, in which the covariance matrix was blended with a scaled identity matrix corresponding to 1% of its mean eigenvalue. The eigenvectors were taken as spatial filters, transposed and multiplied by the broadband markers data matrix to reconstruct the time series of the target signal components. When applying each spatial filter to the markers data matrix, the resulting signal component is physiologically and kinematically interpretable as the body network activation time series (**y**).

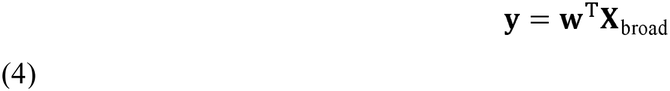

Following the computation of the time series, the spatial projection of the components on the X, Y, and Z spatial axes were computed. To do so, each individual vector of raw weights **w** was multiplied by the **S** covariance matrix. Signed patterns were retained in the core output; absolute magnitudes were used for group displays and spatial similarity to describe the activation strengths associated with the body network ^76^. This operation avoids sign ambiguity inherent to linear decompositions ^37^ and allows the interpretation of activation magnitude as the absolute contribution of a marker to the movement along each spatial dimension. For group display, absolute patterns were averaged before scaling by a common maximum across components and partners within each frequency and condition. The resulting topographical distribution of the components was interpreted as network activation pattern (**a**).

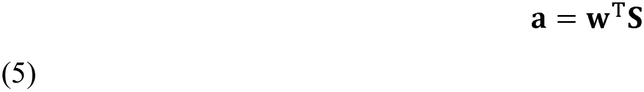

#### Body network landscape

To characterize the global organization of bodily coordination across rhythmic timescales, we first quantified the body network landscape derived from the GED decomposition. For each frequency and experimental condition, the landscape was defined as the distribution of eigenvalues associated with the extracted components, reflecting the relative prominence of frequency-specific body networks (see *Figure 2A*). Eigenvalues were divided by the sum of the complete 66-eigenvalue spectrum within each frequency and participant and expressed as percentages, allowing comparison of their relative contributions. Unlike PCA variance fractions, these normalized GED eigenvalues express relative narrowband-to-broadband covariance contrast, not percentages of marker variance explained.

Rather than selecting a few leading components to retain based on an arbitrary threshold of cumulative variance explained (e.g., 95%), we adopted a data-driven method to estimate how many components are sufficient to describe the effective dimensionality of the eigenspectrum. To this end, we computed effective dimensionality (ED) separately for each frequency-specific decomposition, based on the entropy of the eigenspectrum ^5,45,47^. ED was quantified using an entropy-based index that estimates the effective number of uncorrelated components contributing to the signal, derived from the normalized eigenvalue distribution ^45,46^. Conceptually, this measure reflects how evenly normalized eigenvalue contributions are distributed across components within each frequency, providing an effective rank without an arbitrary retention threshold (see *Figure 2B*).

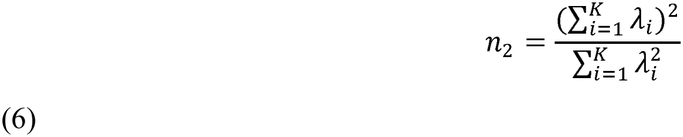

Here, K denotes the number of eigenvalues in the complete spectrum (66 in this study). Network landscape profiles were examined across beat-normalized frequencies, ranging from one-eighth of the beat to four times the beat frequency, thereby capturing sub-metric, metric, and supra-metric levels of coordination. This frequency axis provides a compact characterization of how the prominence of body networks is distributed across rhythmic timescales, and it forms the basis for comparing frequency-specific structure across experimental manipulations.

#### Spatial activation patterns of body networks

For each frequency and for the first two components, we next examined the spatial activation patterns associated with the extracted body networks. Spatial activation patterns were obtained by projecting the GED spatial filters back onto the covariance structure of the narrowband signal, yielding marker-wise activation coefficients along the X, Y, and Z spatial axes.

To address the sign indeterminacy inherent to linear decompositions, spatial activation patterns were converted to absolute values prior to group-level analyses and spatial similarity measures. For visualization, absolute patterns were averaged across retained trials and then dyads within each condition. A common maximum across components and partners was then used to scale each frequency and condition between 0 and 1.

Spatial activation patterns were inspected separately for each metric level of interest (beat/4, beat/2, beat, and beat×2), and for each of the retained leading components. This allowed us to characterize the dominant spatial organizations of bodily coordination at the rhythmic timescales of interest (see *Figure 3*). In addition to full 3D spatial representations, supplementary analyses examined axis-specific contributions by re-estimating GED with only X, Y, or Z coordinates retained and the other coordinates set to zero, thereby testing the sensitivity of our approach (see *Supplementary Material*).

Importantly, because GED was performed independently for each participant, individual differences in spatial activation patterns were preserved. This enables direct comparisons of body-network organization across individuals and the subsequent computation of spatial coordination measures within dyads.

### Dyadic analyses of frequency-specific coordination

To investigate how frequency-specific body networks contribute to interpersonal coordination, dyadic analyses were conducted at each metric level of interest, focusing on both temporal and spatial dimensions of coordination.

#### Temporal coordination: recurrence quantification analysis (RQA)

Temporal coordination between partners was assessed using phase-space Recurrence Quantification Analysis (RQA) ^20,23,42,50,77,78^, applied to the activation time series *y* of the corresponding frequency-specific body network. For each metric level and retained component, these activation time series quantify the moment-to-moment expression of the corresponding body network, providing a compact representation of its temporal dynamics. RQA quantified recurrence in a joint trajectory with one partner per coordinate. Global sign reversal of either partner leaves joint Euclidean distances unchanged, making the approach robust to the sign-indeterminacy of GED. For each dyad, experimental condition, component, and metric level, component activation time series were first low-pass filtered over the full time series using a fourth-order Butterworth filter with forward–backward filtering (cutoff = 10 Hz) to prevent aliasing, downsampled from 250 to 25 Hz, and temporally restricted to a common analysis window from 10 to 45 s after recording onset. Inclusive downsampled indices 251–1126 of 1,500 samples were retained, yielding 876 states for RQA. This fixed window was selected using the documented stimulus onsets and song durations to fall within music presentation for both partners across all trials. The time series were not z-standardized.

##### Joint phase-space construction

For each trial, dyads were embedded in a 2-dimensional phase-space where each partner constitutes a coordinate. For the two partners’ network activation time series y_L,i_ and y_R,i_, joint state vectors were defined as:

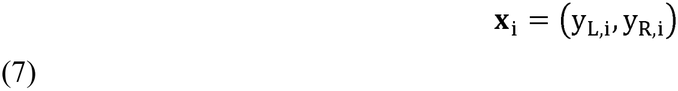

No embedding delay τ or dimension m was estimated, thereby removing the degrees of freedom inherent to time-delayed procedures ^79^. In Eq. 7, y_L,i_ and y_R,i_ denote the two partners’ filtered, downsampled component values at sample i.

The recurrence radius was set separately for each trial, component and metric level to 10% of the maximum pairwise Euclidean distance in the analyzed joint trajectory, in line with common practice in recurrence analyses and our earlier work ^20,23,42,50,80^.

This relative-radius rule did not fix the recurrence rate at 10% and did not use the maximum of separate partner radii. The Theiler window was zero, retaining the identity diagonal. Minimum diagonal and vertical line lengths were both two samples. Components 1 and 2 were analyzed separately.

##### Joint phase-space recurrence and RQA metrics

A recurrence matrix was computed by evaluating pairwise distances between the joint state vectors:

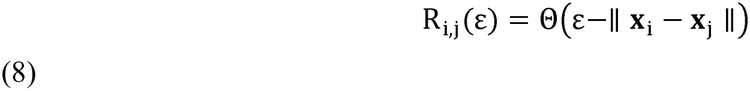

where ε is the recurrence threshold, ‖·‖ denotes the Euclidean norm, and Θ is defined as 1 for a strictly positive argument and 0 otherwise, implementing distance < radius. The recurrence matrix describes returns of the two-dimensional joint trajectory to previously occupied regions of its phase space ^80^. From each joint-state recurrence matrix, RQA metrics were extracted following the definitions of recurrence quantification analysis applied to recurrence matrices. The primary measures of interest were Recurrence Rate (RR) and Determinism (DET). RR quantifies the density of recurrent states in the joint trajectory:

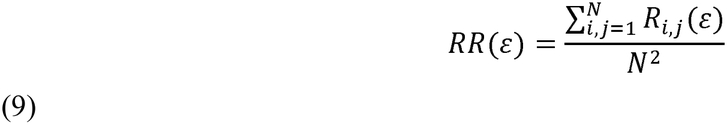

where N is the number of analyzed joint states, and R_i,j_ denotes entries of the recurrence matrix. DET is defined as the proportion of recurrent points forming diagonal line structures of length at least l_min, reflecting the extent to which coupled dynamics evolve in a temporally structured and predictable manner:

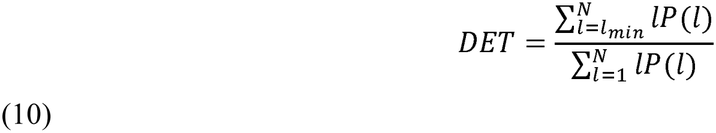

where P(l) is the histogram of diagonal line lengths in the recurrence matrix. RR and DET were expressed as fractions.

RR and DET were computed separately for each dyad, experimental condition, retained component, and metric level (beat/4, beat/2, beat, beat*2), and averaged across retained trials within dyad, condition and metric level before inference. For a comprehensive methodological overview of recurrence quantification analysis, see Marwan et al. ^80^.

#### Spatial coordination: pattern similarity

Complementary to temporal coordination, which captures how body-network dynamics evolve over time, spatial coordination quantifies the extent to which partners recruit similar bodily configurations to express the same frequency-specific body network. Spatial coordination was therefore assessed by comparing the spatial activation patterns of the two partners. For each dyad, condition, component, and metric level, spatial coordination was computed as the Pearson correlation between the partners’ spatial activation patterns *a*, evaluated across the full set of body markers concatenated along the three spatial dimensions.

To avoid ambiguities related to sign indeterminacy inherent to the eigendecomposition ^37^, spatial activation patterns were converted to absolute values prior to computing the correlation. While signed spatial activation patterns contain information about movement direction along a given axis, component sign in linear decompositions is inherently arbitrary. Taking the absolute value therefore is invariant to the arbitrary global sign of a component while also discarding signed relationships between marker coordinates. Consequently, spatial similarity should be interpreted as reflecting the extent to which the same body markers contribute to the underlying rhythmic body network, irrespective of the sign of those contributions. Correlation coefficients were computed at the single-trial level, comparing corresponding components between partners (Component #1 with Component #1, and Component #2 with Component #2), and subsequently averaged across trials for group-level analyses. For statistical modeling, spatial similarity was analyzed on its original correlation scale. A Fisher sensitivity analysis transformed each individual trial correlation with *atanh* before averaging; it did not transform an already averaged correlation. Residual diagnostics for both analyses are reported in the *Supplementary Material*.

### Supplementary analysis

In addition to the primary analyses reported in the Results, a set of complementary control and validation analyses were conducted to assess the robustness and specificity of the FREQ-NESS framework. These include (i) analyses of effective dimensionality across frequencies and conditions, (ii) axis-specific (X, Y, Z) decompositions of spatial activation patterns, (iii) analyses of component sign indeterminacy and its implications for dyadic coupling, (iv) extended polynomial model comparisons and ANOVA tables for recurrence-based and spatial coordination measures, (v) first-component metric prominence, (vi) beat-relative eigenvalue and entropy landscape similarity, and (vii) raw-versus-Fisher spatial sensitivity. Full methodological details, statistical outputs, and additional figures for these analyses are reported in the *Supplementary Material*.

### Statistical analysis

Statistical analyses followed the same rationale for a set of dependent variables computed with our dyadic analyses. These were two measures of *temporal coordination* (recurrence rate, RR; determinism, DET) and one measure of *spatial coordination* (spatial similarity, Mirroring). Linear mixed-effects models were fitted by restricted maximum likelihood (REML), with Type III tests and Satterthwaite degrees of freedom. In all models, Visual contact and Musical input were included as fixed factors, and Dyad was included as a random intercept to account for the repeated-measures structure of the data. To improve adherence to model assumptions of normality, RR was natural-log transformed prior to statistical modeling, whereas DET and primary spatial similarity (Mirroring) were analyzed on their original scales.

#### Metric level as a categorical factor

A factorial model was first specified treating Metric as a four-level categorical factor (beat/4, beat/2, beat, beat*2), without assuming any specific functional trend across metric levels:

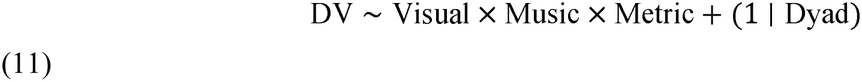

where DV denotes the dependent variables RR, DET, or Mirroring.

#### Metric level as a numeric predictor (model comparison)

To test for systematic trends across metric levels, Metric level was also modeled as the ordered index 1, 2, 3, 4, comparing linear, quadratic, and cubic polynomial expansions by maximum-likelihood refitting:

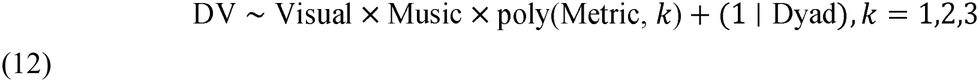

Adding cubic terms improved fit for RR and DET in both components and for spatial similarity in component 1; for component-2 spatial similarity, the quadratic model improved fit but adding cubic terms did not (*Supplementary Table 1*). With four metric levels, the cubic model spans the same fixed-effect space as the categorical model. Given this equivalence, factorial models were retained for the main analyses to preserve the categorical interpretation of the four metric levels, while polynomial model comparisons are reported in *Supplementary Information*.

#### Post-hoc analyses

Post-hoc analyses were conducted separately for each metric level using mixed-effects models of the form:

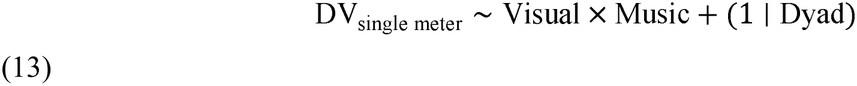

Bonferroni correction was applied across the four metric levels separately for each effect, outcome and component (α = 0.0125 for the uncorrected tests).

## Code and data availability statement

The *FREQNESS Mocap Toolbox* for Matlab, as well as the complete analysis pipeline used in the present study, are publicly available through the following GitHub repository: https://github.com/mattiaRosso92/Mocap/tree/main

Motion capture data, musical stimuli, and metadata are publicly available on the IIT Dataverse at https://doi.org/10.48557/UR2GBG.

Motion capture data were further pre-processed and analysed using Matlab R2024b (MathWorks, Natick, Massachusetts, United States of America). Statistical analyses were carried out in R (version 4.5.0).

## Authors contribution

M.R. and L.B. conceived the hypotheses. F.B. and G.N. designed the experiment and collected and pre-processed the data. M.R. analysed the data and implemented the code for the FREQ-NESS toolbox for mocap. P.K., P.T., P.V., and G.N. provided essential help to interpret and frame the results within the scientific literature. M.R. wrote the first draft of the manuscript. M.R. produced the figures. All the authors contributed to and approved the final version of the manuscript.

## Conflict of interest

The authors declare no conflict of interest.

## Acknowledgements

The Center for Music in the Brain (MIB) is funded by the Danish National Research Foundation (project number DNRF117), The Lundbeck Foundation (R469-2024-1573), and Købmand Herman Sallings Fond, awarded to P.V. The data collection was supported by an ERC StG Grant (MUSICOM, grant number 948186), awarded to G.N.

M.R. is supported by Center for Music in the Brain and Nordic Mensa Fund. L.B. is supported by Sapere Aude: Independent Research Fund Denmark (DFF) Research Leader (grant ID: 10.46540/5253-00003B), Center for Music in the Brain, Linacre College of the University of Oxford, Nordic Mensa Fund, and the Society for Education and Music Psychology (SEMPRE’s 50th Anniversary Awards Scheme).

## Notes

https://github.com/mattiaRosso92/Mocap/tree/main/FREQNESS_Mocap_Toolbox

https://doi.org/10.48557/UR2GBG

### Competing Interest Statement

The authors have declared no competing interest.

