## Supplementary Material for "The body as a network, rhythm as the principle: a FREQ-NESS analysis of human movement"

We examined axis-specific bodily networks, lower-ranked components, metric prominence and landscape similarity. All analyses included 35 dyads and 1,119 retained trials. Only one empty original recording of dyad #32 was excluded. Conditions crossed Visual contact (absent/present) and Musical input (different/same). Unless stated otherwise, individual measures were averaged across trials and then partners, giving equal weight to each dyad. Curves and error bars show means and SEMs across dyads. Re-estimation controls are descriptive, without additional inferential tests.

#### *Network landscapes and effective dimensionality across conditions*

We first examined the network landscape separately for each experimental condition. Effective dimensionality was computed from the complete 66-eigenvalue spectrum at each frequency, as the squared sum of the eigenvalues divided by their sum of squares. The first two components accounted for 95.5%, 92.7%, 97.0%, 79.9% of the normalized eigenspectrum at beat/4, beat/2, beat and 2 × beat, respectively. The corresponding mean effective dimensionalities were 2.12, 2.17, 1.71, 2.71.

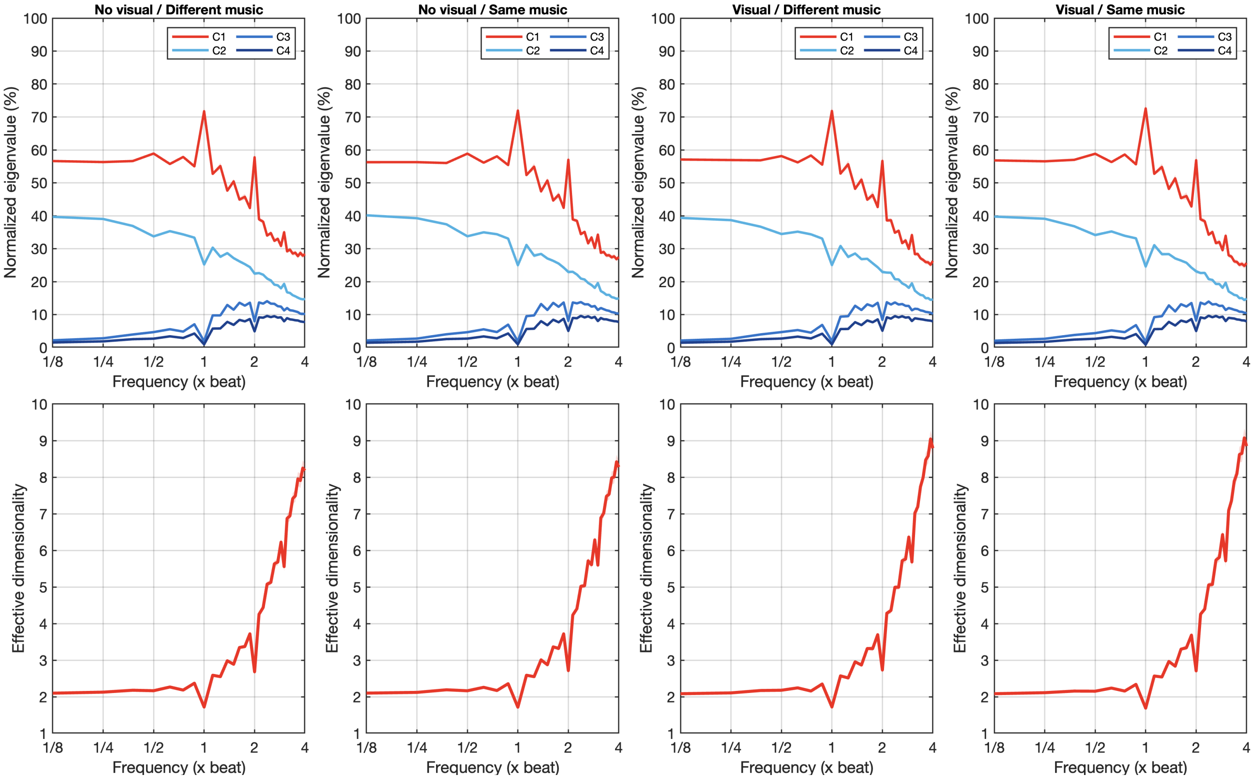


**Supplementary Figure 1. Condition-specific network landscapes and effective dimensionality.** Upper panels show the first four components; lower panels show effective dimensionality computed from the full eigenspectrum. Frequencies are expressed relative to each participant’s musical beat and displayed on a logarithmic axis. Shading denotes ± SEM across 35 dyads.

#### *Axis specific network estimation*

To assess the contribution of each spatial dimension, we repeated GED after retaining only the X, Y or Z coordinates. Coordinates from the other dimensions were set to zero before estimation, preserving the original 66-coordinate representation and regularization convention. These controls therefore represent separate decompositions, rather than projections of the full XYZ solution onto an individual axis. The No Visual contact–Different Music condition is shown.

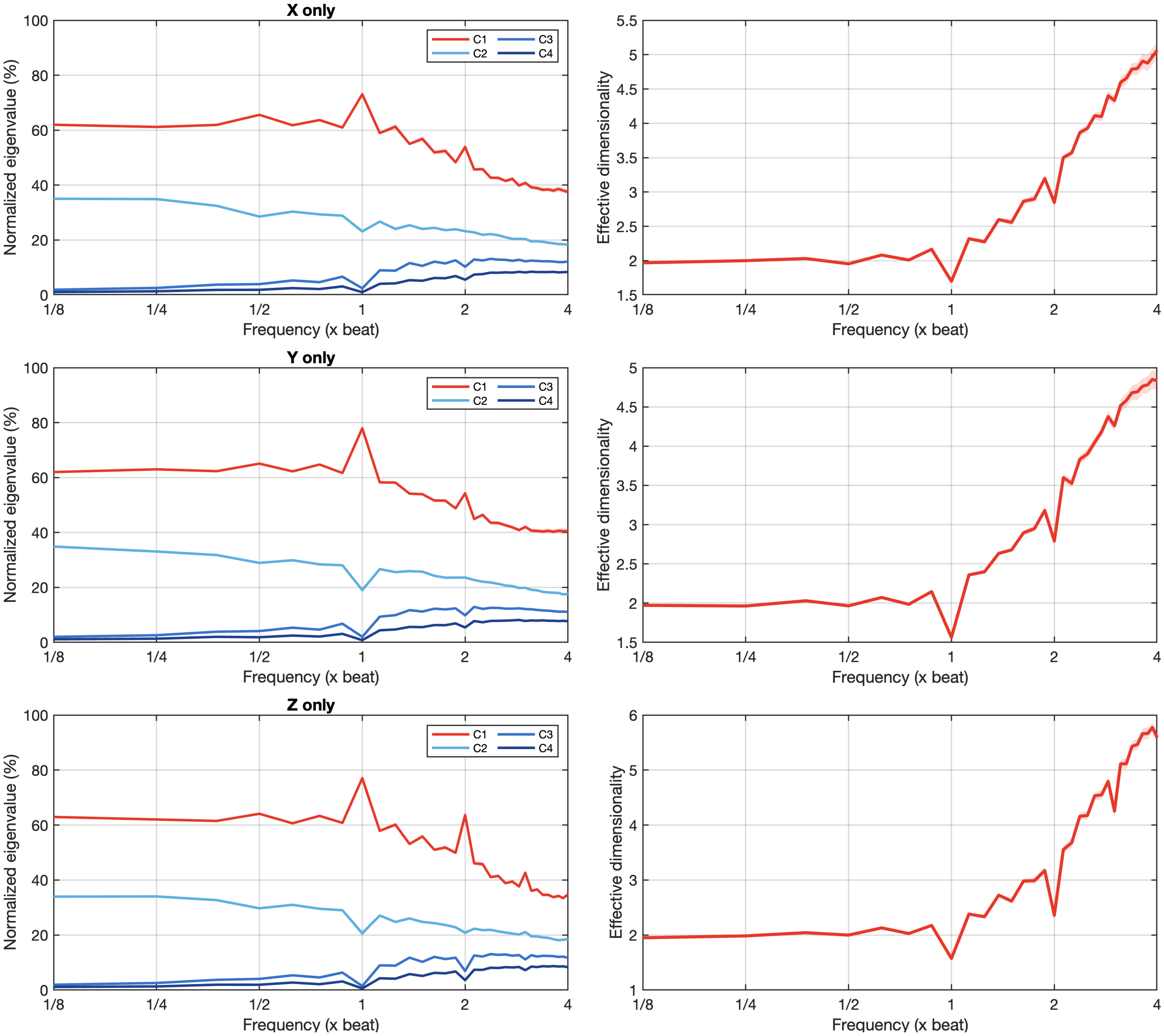



**Supplementary Figure 2. Axis-only GED landscapes and effective dimensionality.** Rows show X-, Y- and Z-only input. The first four normalized eigenvalues are shown on the left and effective dimensionality on the right. Shading denotes ± SEM across 35 dyads.

#### *Spatial activation patterns across components*

We inspected the first four components at each metric level in the full XYZ solution. Spatial patterns were converted to absolute magnitudes before trial and group averaging. For display, a common maximum across components and partners was used within each frequency and condition. This shared scale preserves magnitude differences between leading and lower-ranked components. Marker size varies inversely with the normalized SEM, following the study visualization convention. The displayed body positions are a reference configuration, not an estimate of an average pose.

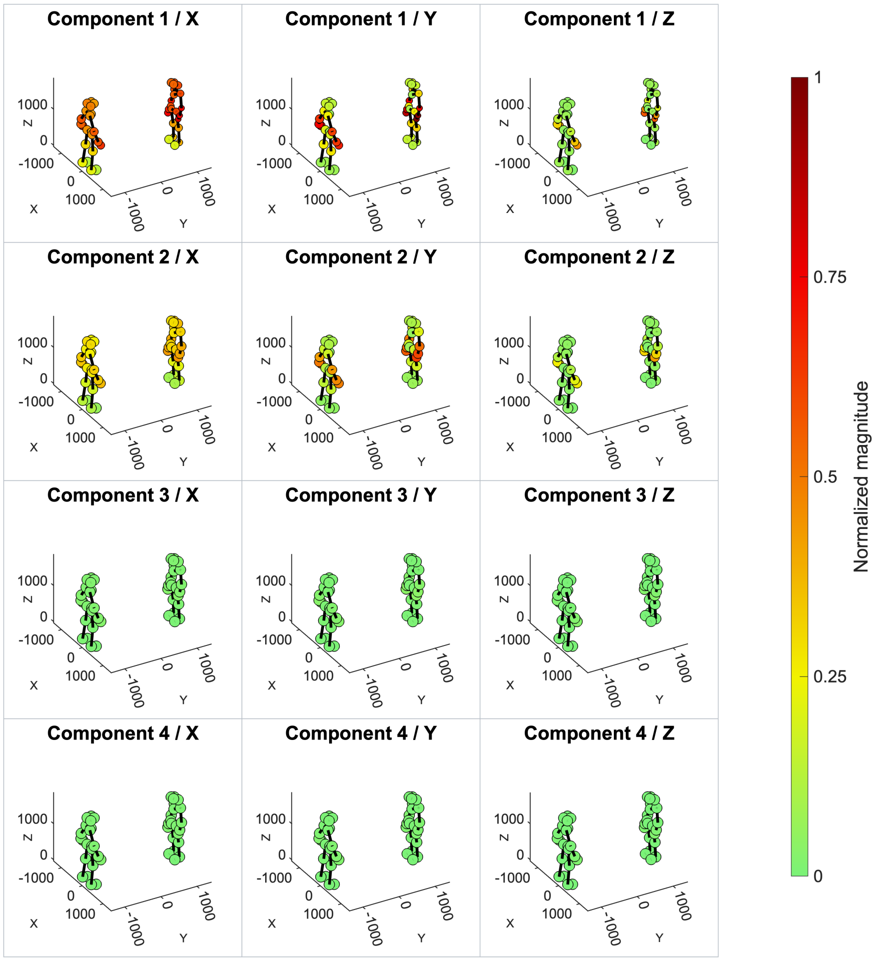


**Supplementary Figure 3. Full XYZ spatial activation patterns at beat/4.** Rows show components 1–4 and columns show the X, Y and Z contributions. Colors indicate normalized absolute magnitude on a common scale across components and partners. The No visual contact–Different music condition is shown, using all 35 dyads.

### *Spatial activation patterns at one half beat*

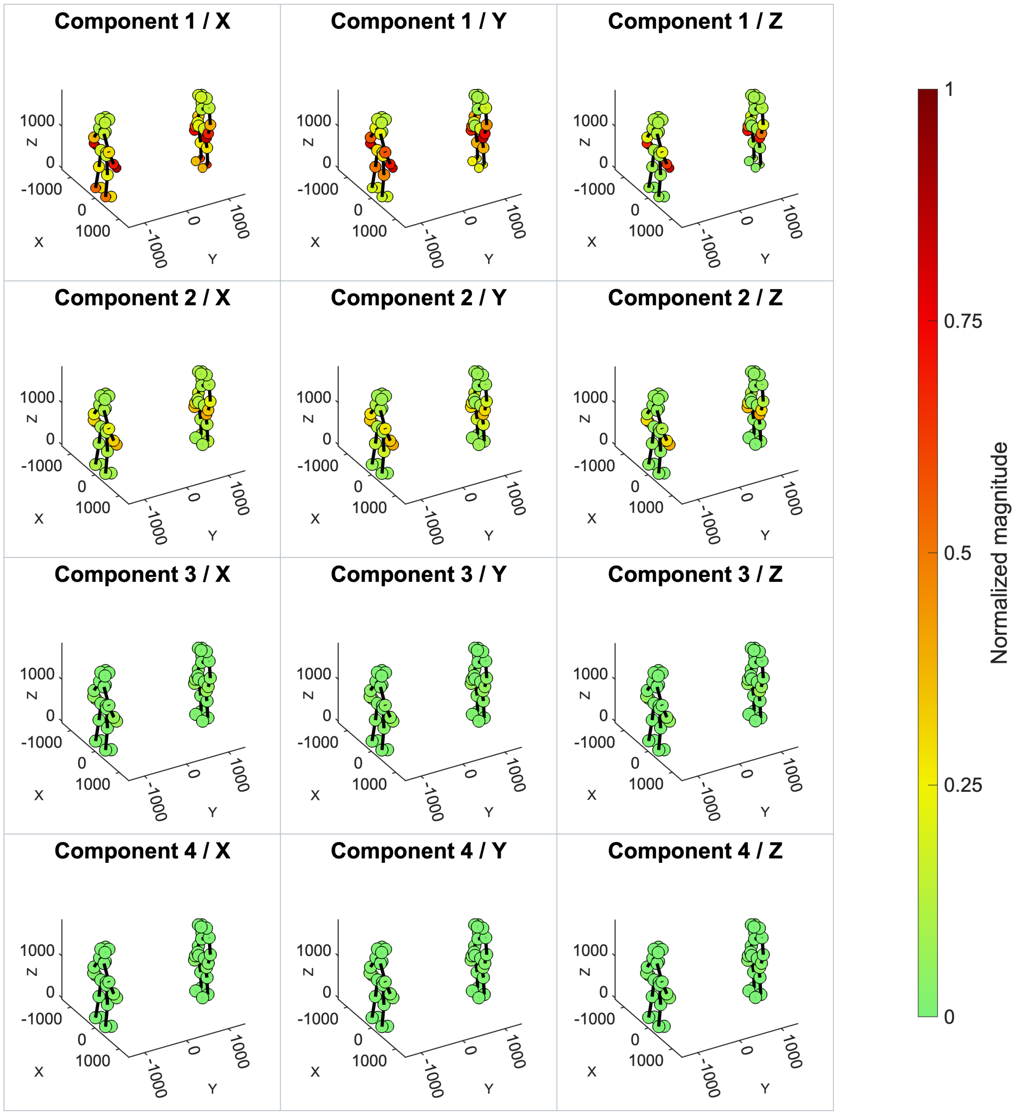


**Supplementary Figure 4. Full XYZ spatial activation patterns at beat/2.** Rows show components 1–4 and columns show the X, Y and Z contributions. Colors indicate normalized absolute magnitude on a common scale across components and partners. The No visual contact–Different music condition is shown, using all 35 dyads.

#### *Spatial activation patterns at the beat*

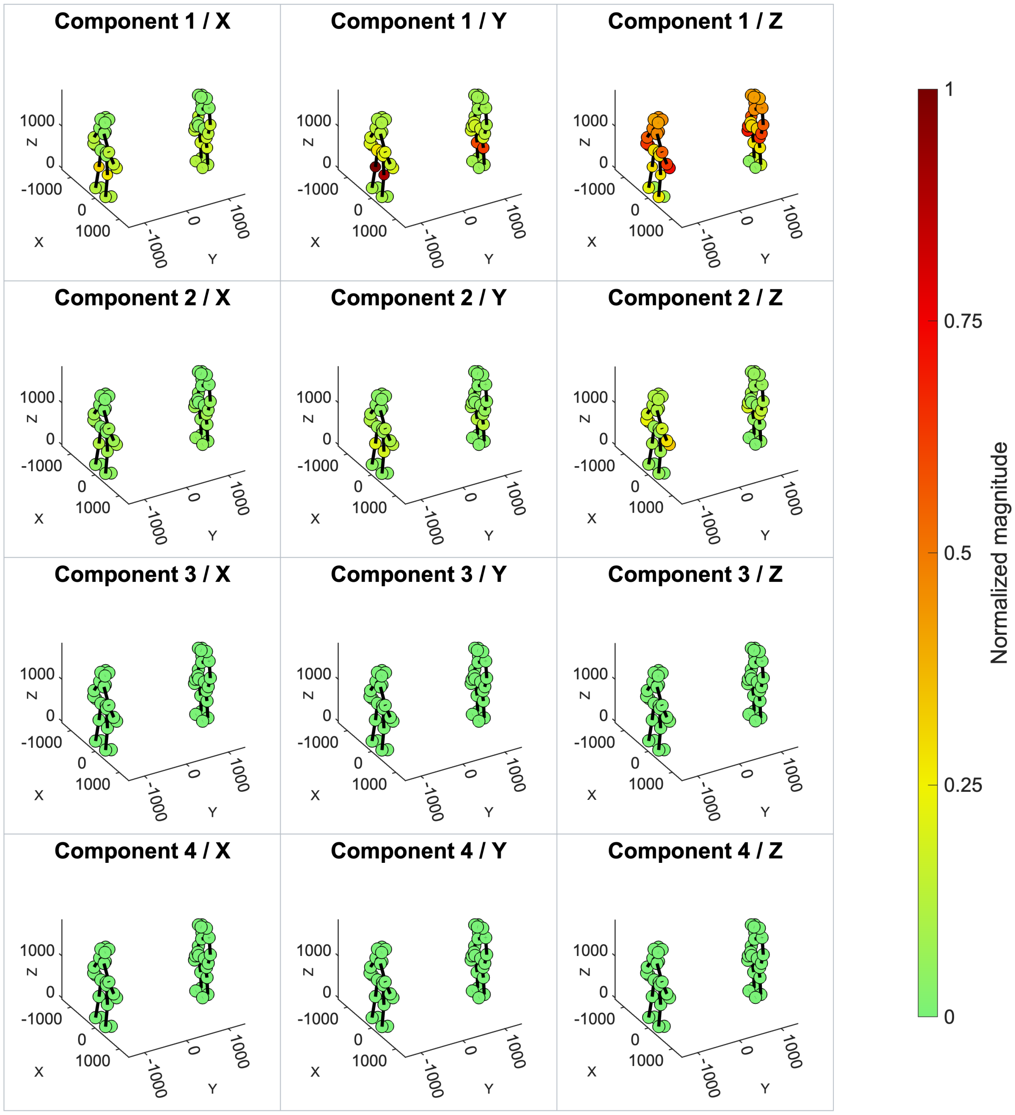


**Supplementary Figure 5. Full XYZ spatial activation patterns at beat.** Rows show components 1–4 and columns show the X, Y and Z contributions. Colors indicate normalized absolute magnitude on a common scale across components and partners. The No visual contact–Different music condition is shown, using all 35 dyads.

### *Spatial activation patterns at twice the beat*

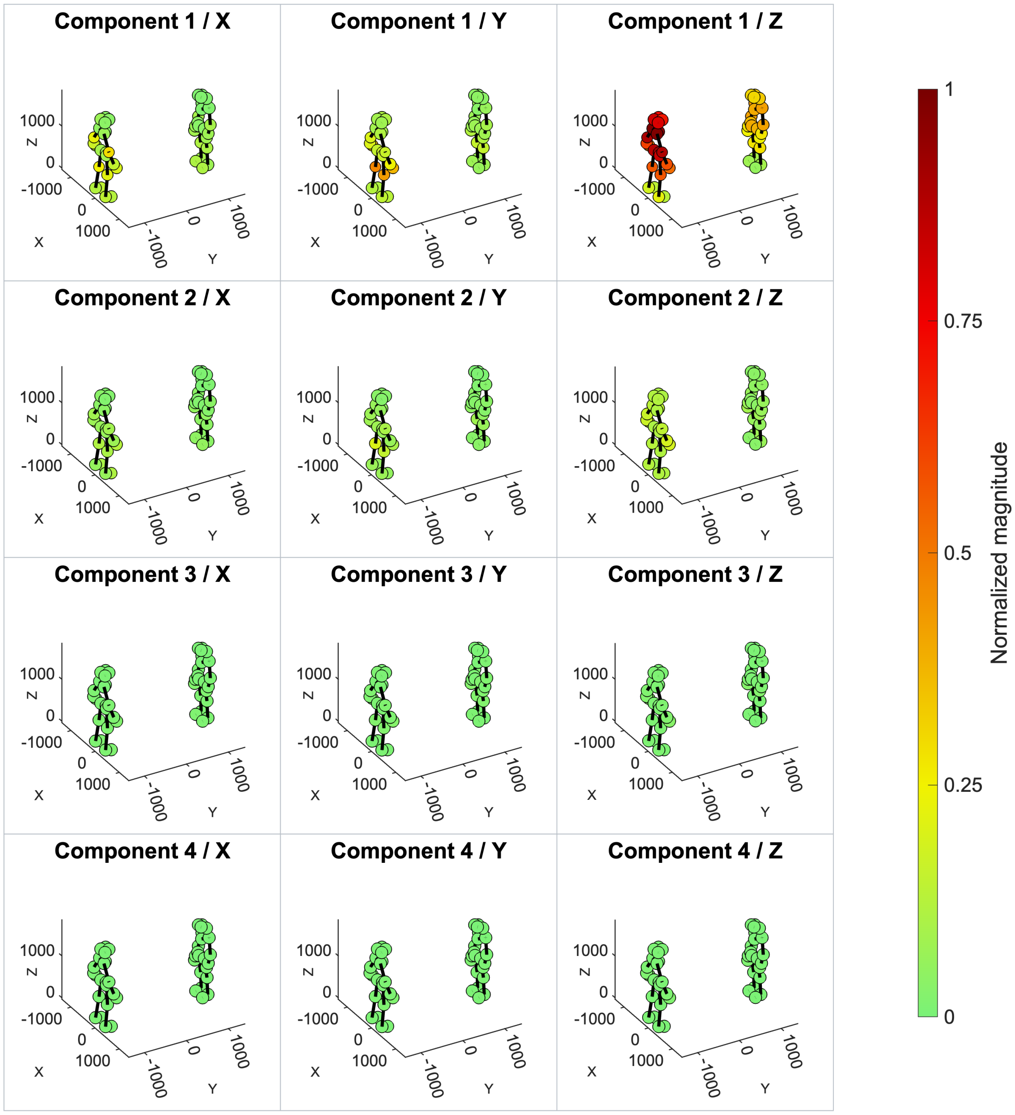



**Supplementary Figure 6. Full XYZ spatial activation patterns at 2 × beat.** Rows show components 1–4 and columns show the X, Y and Z contributions. Colors indicate normalized absolute magnitude on a common scale across components and partners. The No visual contact–Different music condition is shown, using all 35 dyads.

*Spatial patterns from X only estimation*

For the X-only control, we visualized the activation pattern along the retained axis. The other coordinates were zero during estimation. The color scale is shared across components and partners within each metric level.

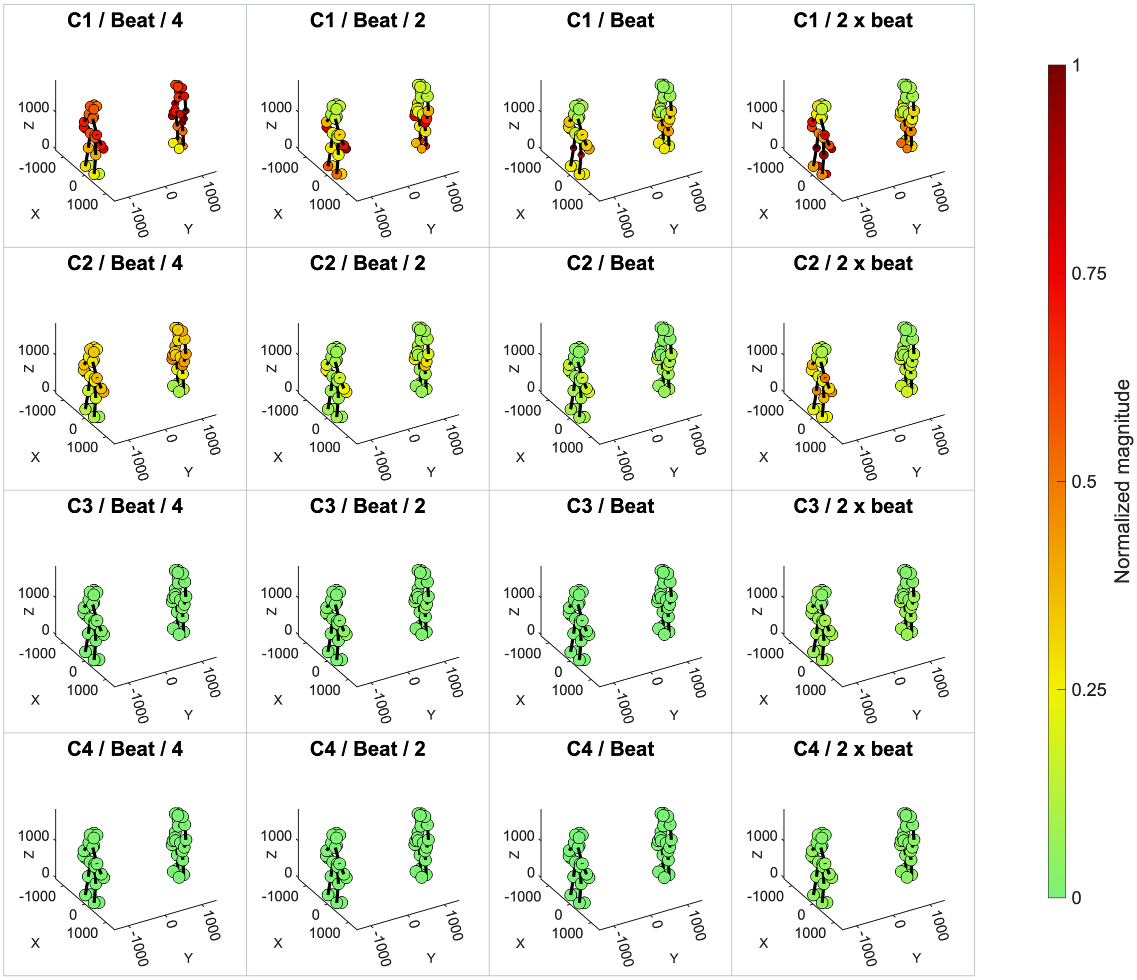


**Supplementary Figure 7. X-only spatial activation patterns.** Rows show components 1–4 and columns show beat/4, beat/2, beat and 2 × beat. The corresponding landscape is shown in the axis-specific comparison. All summaries include 35 dyads.

*Spatial patterns from Y only estimation*

For the Y-only control, we visualized the activation pattern along the retained axis. The other coordinates were zero during estimation. The color scale is shared across components and partners within each metric level.

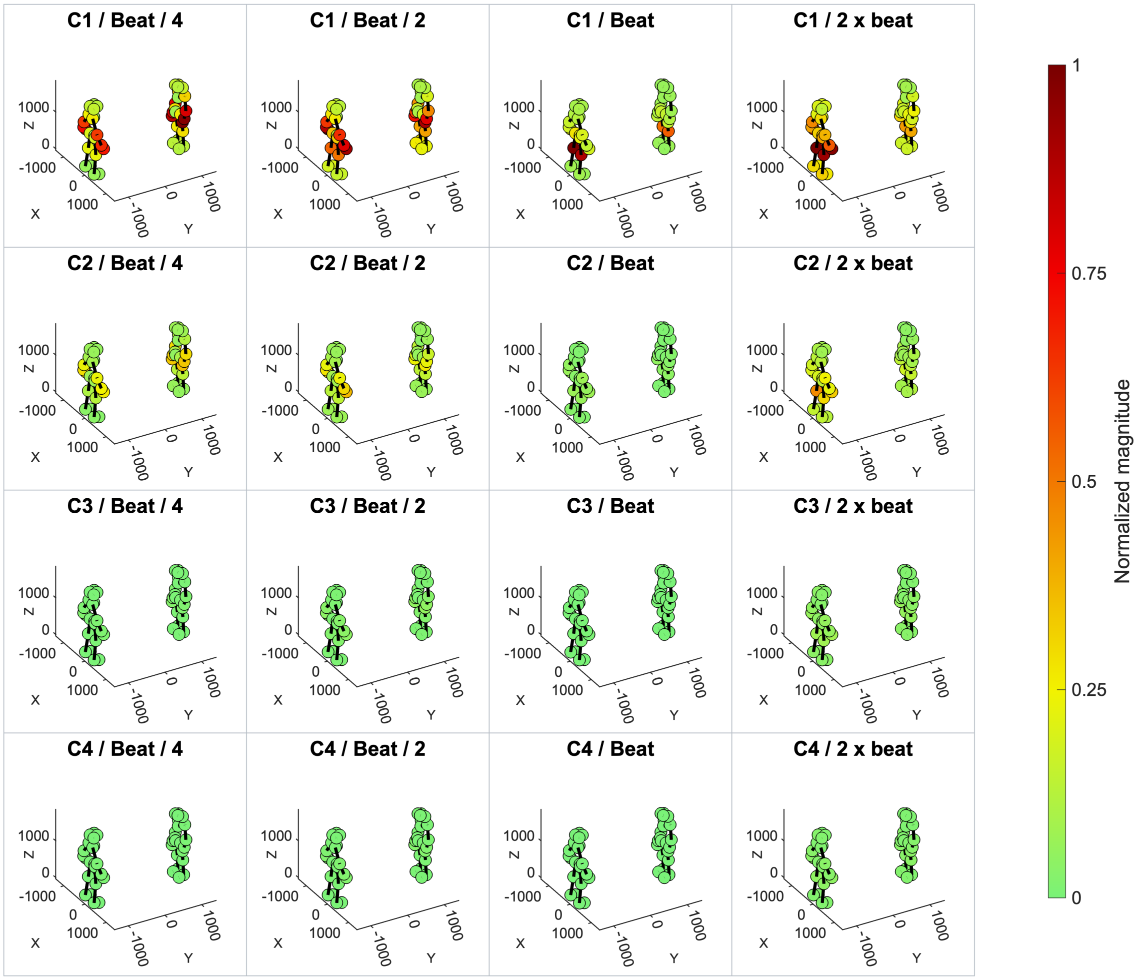



**Supplementary Figure 8. Y-only spatial activation patterns.** Rows show components 1–4 and columns show beat/4, beat/2, beat and 2 × beat. The corresponding landscape is shown in the axis-specific comparison. All summaries include 35 dyads.

#### *Spatial patterns from Z only estimation*

For the Z-only control, we visualized the activation pattern along the retained axis. The other coordinates were zero during estimation. The color scale is shared across components and partners within each metric level.

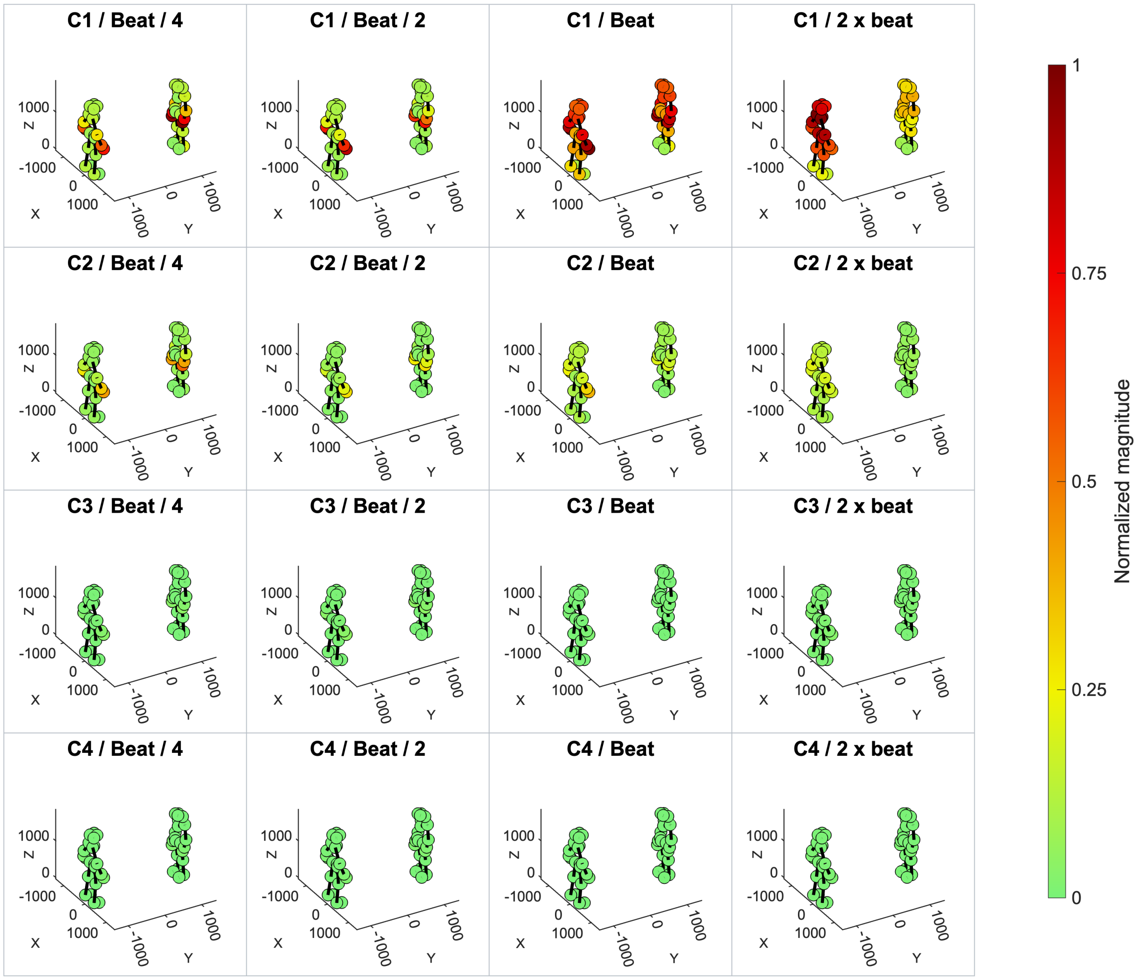


**Supplementary Figure 9. Z-only spatial activation patterns.** Rows show components 1–4 and columns show beat/4, beat/2, beat and 2 × beat. The corresponding landscape is shown in the axis-specific comparison. All summaries include 35 dyads.

##### *Spatial similarity between the first two components*

To quantify whether the first two components expressed similar bodily configurations, we correlated their absolute spatial activation patterns across the 66 marker coordinates, separately for each participant, frequency and trial. These correlations describe within-participant similarity between components and are distinct from the between-partner spatial coordination measure. Following the original analysis, the descriptive curve averages the available participant–trial correlations across all conditions; trials therefore receive equal weight in this figure.

The group-mean correlations ranged from 0.28 to 0.46 across frequencies. The components therefore showed partially overlapping distributions of marker contributions without expressing identical spatial patterns. This comparison concerns activation patterns; orthogonality of decomposition filters does not require their absolute activation patterns to be uncorrelated.

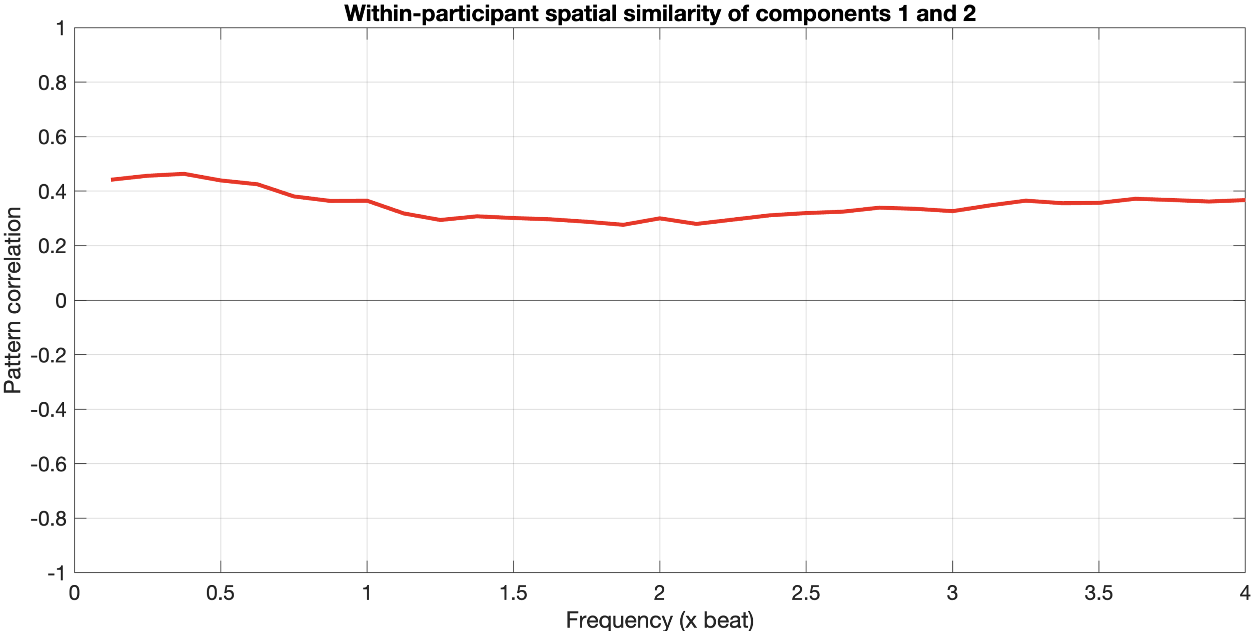


**Supplementary Figure 10. Spatial pattern correlation between components 1 and 2 within participants.** Pearson correlations were computed on absolute marker contributions and averaged across retained observations from all 35 dyads. The horizontal reference line marks zero correlation.

##### *Component sign indeterminacy*

The sign of a component is arbitrary in a linear eigendecomposition. We therefore evaluated its implications for the measures retained here. For spatial coordination and the within-participant comparison above, taking absolute activation patterns makes the result invariant to a global sign reversal of either component. This convention quantifies the distribution of contribution magnitudes and does not preserve signed directional relationships between body coordinates.

For phase-space RQA, each partner contributes one coordinate to the joint state. Reversing the sign of either coordinate reflects the trajectory about an axis. Euclidean distances between all pairs of states, their maximum and the resulting 10%-of-maximum threshold remain unchanged. Consequently, the recurrence matrix, RR and DET are invariant to such sign reversals. This is an algebraic property of the implemented distance and threshold rule, applicable to every trial, rather than an additional empirical test of coupling.

*Temporal recurrence in the first component*

For comparison with the second component, we show the condition profiles of the first component using the same 35-dyad phase-space RQA. The factorial RR model showed effects of Visual contact, Musical input and Metric level, together with a Visual-by-Music interaction ($p = .028$). Interactions involving Metric level were not significant. Bonferroni-corrected follow-ups identified a Visual-by-Music interaction at beat ($p = .018$) and Music effects at beat/4 ($p = .0214$) and beat ($p < .001$). The localized interaction significance does not establish a difference in Visual-by-Music interactions between metric levels.

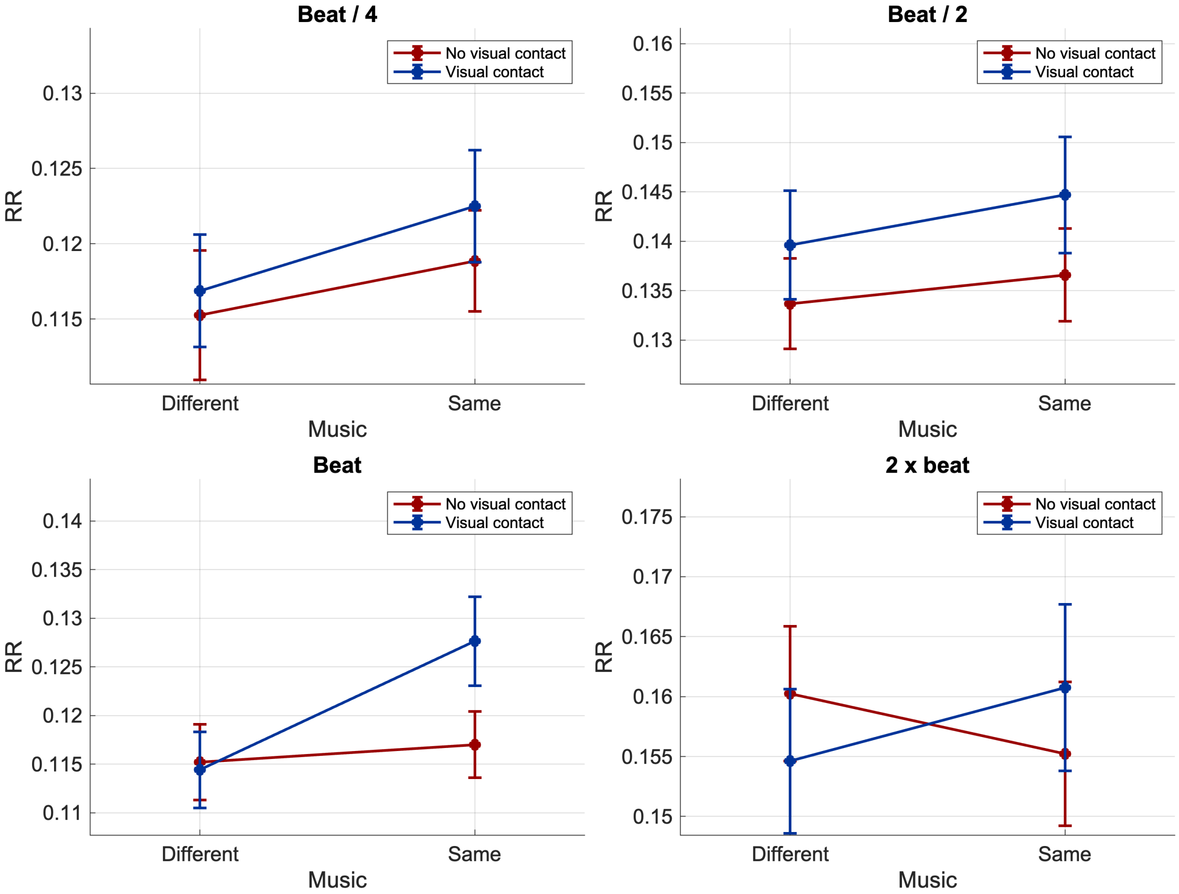



**Supplementary Figure 11. Recurrence rate for component 1.** Original-scale means and SEMs are shown across all four conditions and metric levels. Models used log RR and 35 dyads. Red and blue denote absence and presence of visual contact.

##### *Determinism in the first component*

The factorial DET model showed effects of Musical input and Metric level, and a Music-by-Metric interaction ($p < .001$). Bonferroni-corrected Music effects occurred at beat/4 ($p = .0142$) and beat ($p < .001$). No Visual effect passed correction ($2 \times$ beat: $p = .080$); the overall Visual effect and Visual-by-Metric interaction were not significant.

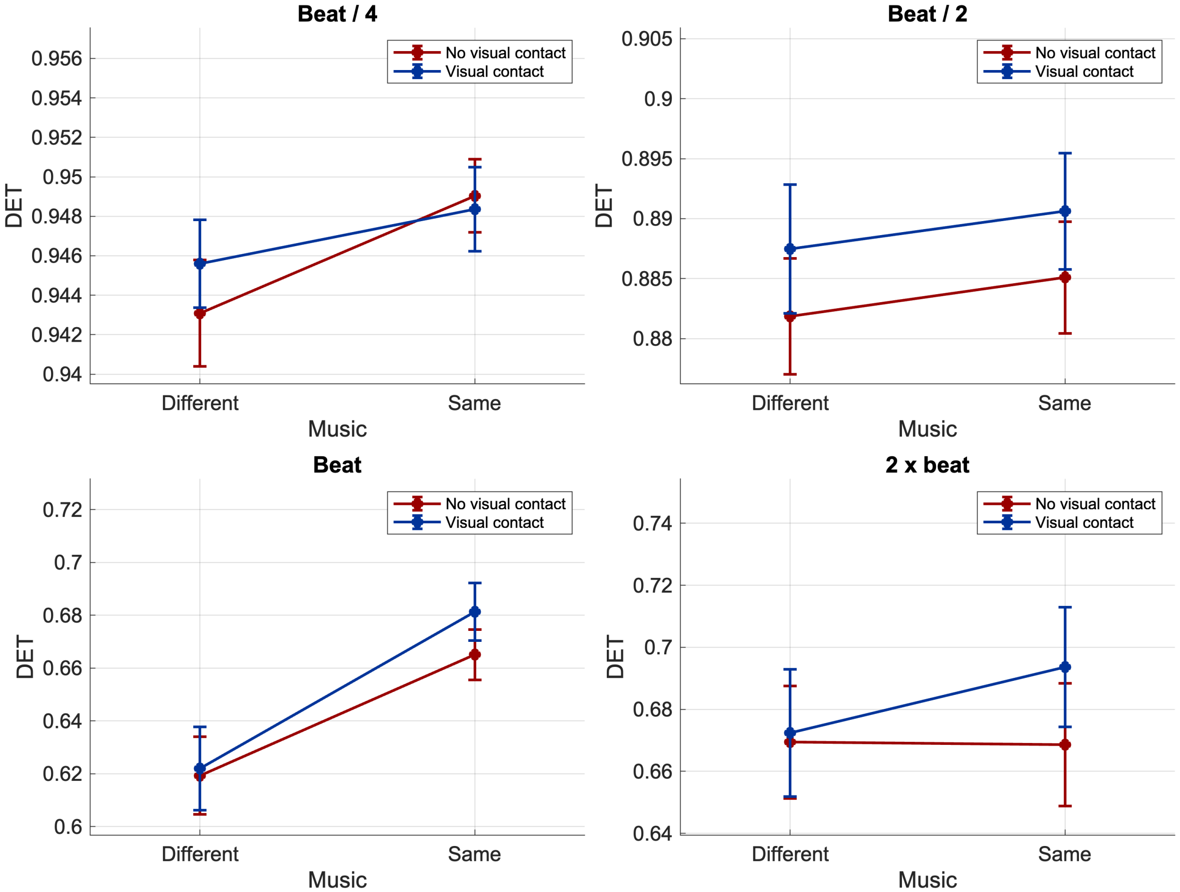


**Supplementary Figure 12. Determinism for component 1.** Points show means and error bars denote SEMs across 35 dyads. Both the plotted values and the modeled dependent variable are on the original scale.

#### *Spatial coordination in the first component*

For the first component, the raw-correlation factorial model showed effects of Visual contact and Metric level. Musical input and all interactions were nonsignificant. The Bonferroni-corrected Visual effect was significant at beat ($p < .001$); none of the other level-specific effects survived correction. The absence of a Visual-by-Metric interaction again limits claims of uniquely beat-specific modulation.

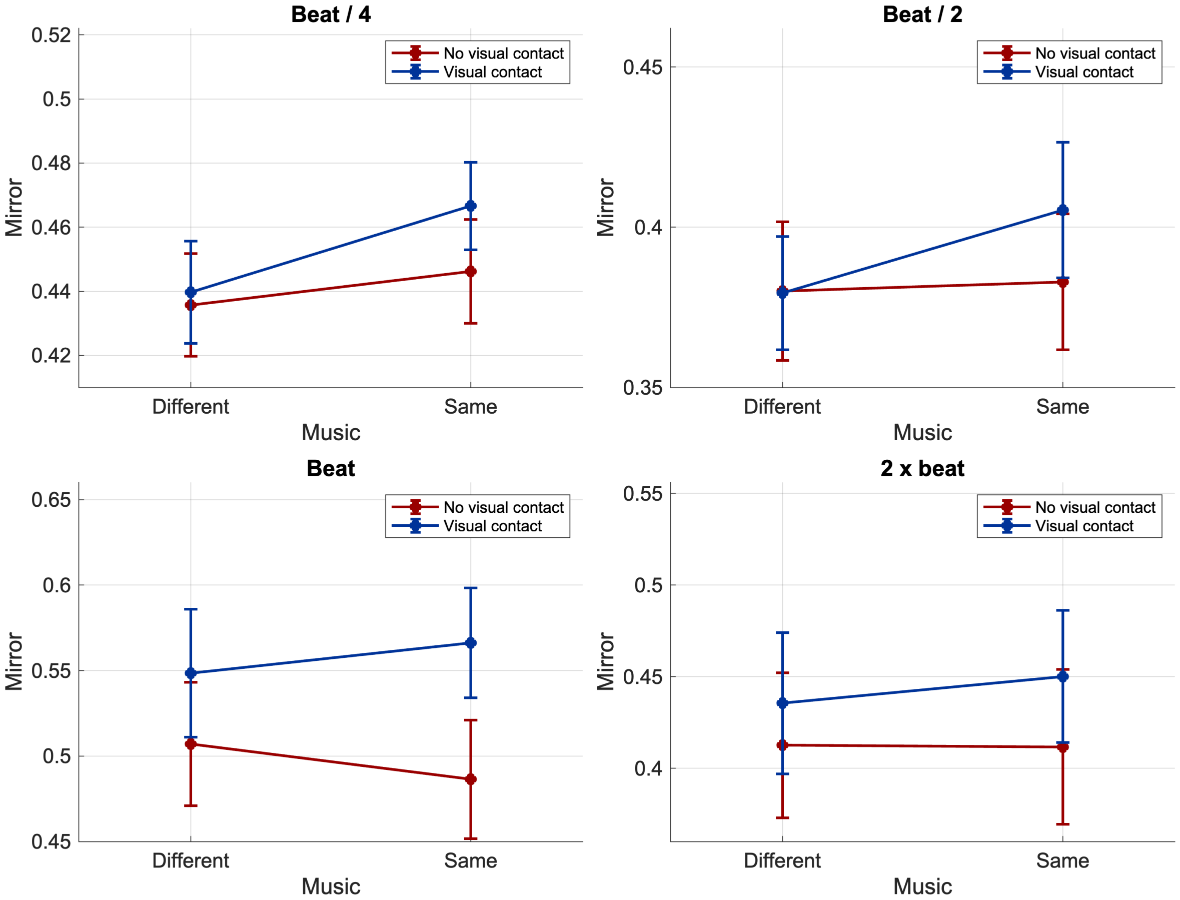


**Supplementary Figure 13. Spatial coordination for component 1.** Means and SEMs of raw partner-pattern correlations are shown for 35 dyads. Correlations were computed on absolute activation patterns within each trial and then averaged within dyad and condition.

##### *Coordination in the second component*

We repeated the coordination analyses for the second body network using the same retained trials and settings as for the first. Temporal recurrence was computed from non-standardized network activation time series after filtering the full time series with a fourth-order Butterworth filter at a physical 10-Hz cutoff using filtfilt and downsampling from 250 to 25 Hz. The interval from 10 to 45 s after recording onset was then retained, using inclusive downsampled indices 251–1126 (876 samples). Each partner formed one dimension of the joint phase space; recurrences were defined by Euclidean distances strictly below 10% of the maximum joint distance. The Theiler window was zero, retaining the identity diagonal; minimum diagonal and vertical line lengths were both two samples. RR and DET were expressed as fractions.

For RR, the factorial model showed effects of Musical input and Metric level, but no significant effect of Visual contact or interaction. After Bonferroni correction across the four metric levels, the Musical-input effect was significant at beat/4 ($p = .0440$). For DET, Metric level was significant in the factorial model, whereas the overall Musical-input effect did not reach the .05 threshold ($p = .107$). The retained level-specific tests showed Musical-input effects at beat/4 ($p = .01153$) and beat ($p = .00383$). These follow-up results do not establish a significant Music-by-Metric interaction.

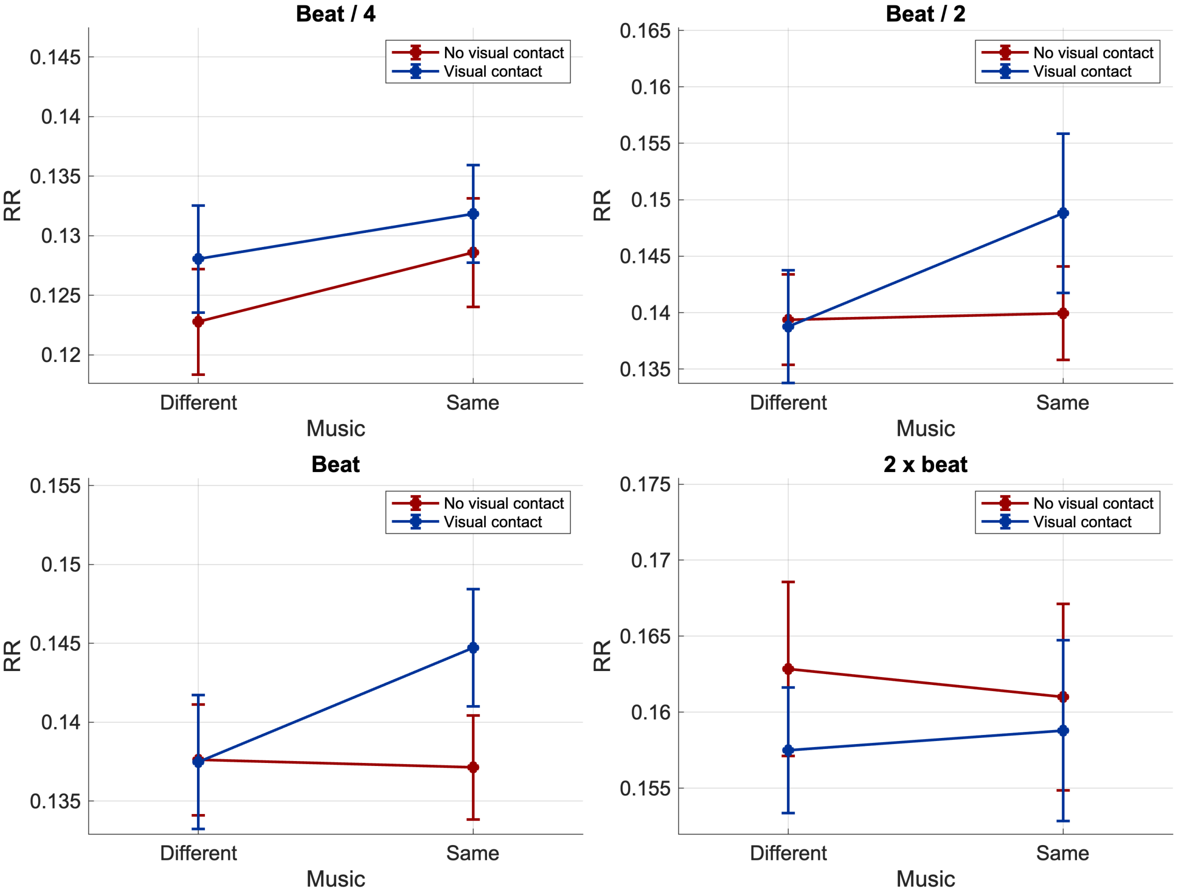


**Supplementary Figure 14. Recurrence rate for component 2 across the four metric levels.** Red and blue indicate absence and presence of visual contact, respectively. Points and error bars show original-scale means ± SEM across 35 dyads. Inferential models used log-transformed RR.

#### *Determinism in the second component*

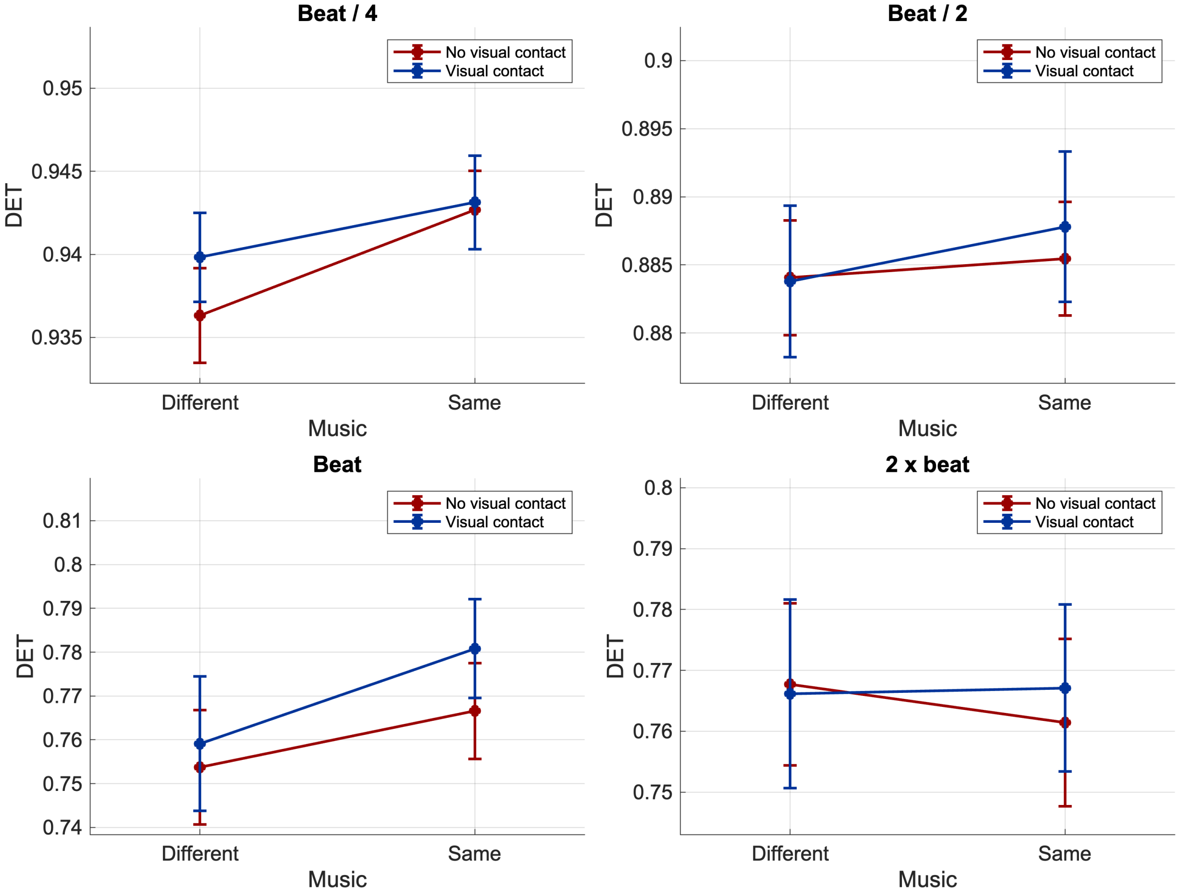


**Supplementary Figure 15. Determinism for component 2.** The four panels show beat/4, beat/2, beat and 2 × beat. Means and SEMs are shown on the original scale, which was also used in the inferential models. All 35 dyads are included.

#### *Spatial coordination in the second component*

Spatial coordination was quantified as the Pearson correlation between the partners’ absolute activation patterns and averaged across retained trials within each dyad and condition. The raw-correlation factorial model showed effects of Visual contact and Metric level, without a reliable Musical-input effect or interaction. Bonferroni-corrected Visual-contact effects were significant at beat ($p = .033$) and $2 \times$ beat ($p < .001$). The absence of a Visual-by-Metric interaction means that this pattern should not be interpreted as formal evidence that the Visual effect differs between metric levels.

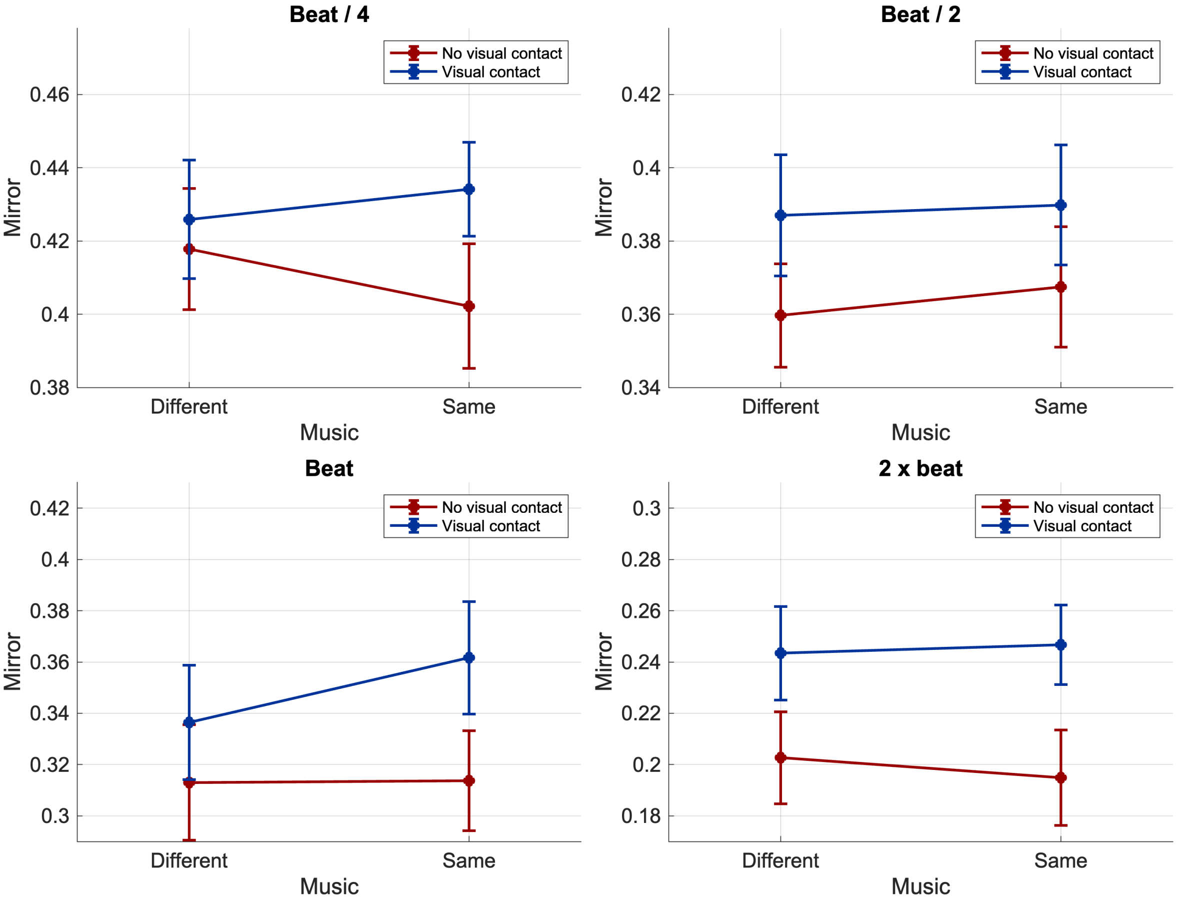


**Supplementary Figure 16. Spatial coordination for component 2.** Points show mean raw pattern correlations and error bars denote ± SEM across 35 dyads. The inferential model used raw correlations rather than Fisher-transformed values.

#### *Extended statistical model comparisons*

For each coordination outcome and component, we compared linear, quadratic and cubic representations of ordered Metric level, including interactions with Visual contact and Musical input and a random intercept for Dyad. Comparisons used maximum likelihood. With four metric levels, the cubic model spans the same fixed-effect space as the factorial representation; it does not provide an independent test that the data follow a uniquely cubic biological law.

**Supplementary Table 1.** Maximum-likelihood model comparisons. Smaller AIC indicates better relative fit. RR is log-transformed; DET and spatial correlation are untransformed.

| Outcome | Linear AIC | Quadratic AIC | Cubic AIC |
| --- | --- | --- | --- |
| RR C1 | -382.41 | -402.00 | -602.35 |
| DET C1 | -1188.42 | -1231.59 | -1587.20 |
| Mirror C1 | -393.08 | -387.65 | -437.81 |
| RR C2 | -624.89 | -621.58 | -645.62 |
| DET C2 | -1706.66 | -1750.16 | -1877.58 |
| Mirror C2 | -964.33 | -973.49 | -969.31 |

The cubic model improved fit over the quadratic model for RR and DET in both components and for spatial coordination in component 1. For component-2 spatial coordination, the quadratic model improved on the linear model (likelihood-ratio $\chi^2(4) = 17.16$, $p = .0018$), whereas adding cubic terms did not improve fit ($\chi^2(4) = 3.82$, $p = .431$). A cubic model was therefore not uniformly preferred across outcomes. Factorial models are reported consistently to retain the experimental interpretation of the four metric levels.

The following tables report all factorial effects and all level-specific tests, including nonsignificant results. Factorial models treated Metric level as categorical and used restricted maximum likelihood, Type III tests and Satterthwaite degrees of freedom. They used 560 dyad-by-condition-by-metric observations per outcome; each follow-up model used 140 dyad-by-condition observations. Bonferroni correction was applied across the four levels separately for each effect, outcome and component. These corrections do not cover the entire collection of supplementary analyses.

#### *Statistical results for recurrence rate*

**Supplementary Table 2.** Type III factorial tests. Numerator $df = 3$ for effects containing Metric and 1 otherwise; denominator $df \approx 510$. P-values are not corrected across these factorial terms.

| Effect | Component 1 F; p | Component 2 F; p |
| --- | --- | --- |
| Visual | 5.88; .016 | 1.90; .169 |
| Music | 10.72; .001 | 4.95; .026 |
| Meter | 165.17; < .001 | 82.68; < .001 |
| Visual × Music | 4.85; .028 | 1.94; .164 |
| Visual × Meter | 0.93; .428 | 1.31; .269 |
| Music × Meter | 1.62; .183 | 1.07; .363 |
| Visual × Music × Meter | 0.90; .440 | 0.71; .545 |

**Supplementary Table 3.** Bonferroni-corrected p-values for the level-specific tests. Numerator $df = 1$ and denominator $df \approx 102$ for each test.

| Level | Visual p | Music p | Visual × Music p |
| --- | --- | --- | --- |
| C1 Beat/4 | .547 | .021 | 1.000 |
| C1 Beat/2 | .079 | .551 | 1.000 |
| C1 Beat | .075 | < .001 | .018 |
| C1 2 × beat | 1.000 | 1.000 | .409 |
| C2 Beat/4 | .104 | .044 | 1.000 |
| C2 Beat/2 | 1.000 | .374 | .554 |
| C2 Beat | .690 | .459 | .351 |
| C2 2 × beat | 1.000 | 1.000 | 1.000 |

Shapiro–Wilk tests of the factorial-model residuals yielded $W = 0.993$, $p = .0105$ for component 1; $W = 0.981$, $p < .001$ for component 2. These diagnostics concern model residuals, not the marginal distribution of the dependent variable. Outcome transformations were retained from the established analysis (log RR, raw DET and raw spatial correlations); they were not selected to obtain significant condition effects.

##### *Statistical results for determinism*

**Supplementary Table 4.** Type III factorial tests. Numerator $df = 3$ for effects containing Metric and 1 otherwise; denominator $df \approx 510$. P-values are not corrected across these factorial terms.

| Effect | Component 1 F; p | Component 2 F; p |
| --- | --- | --- |
| Visual | 2.78; .096 | 1.18; .277 |
| Music | 15.33; < .001 | 2.61; .107 |
| Meter | 1111.82; < .001 | 659.52; < .001 |
| Visual × Music | 0.81; .367 | 0.33; .569 |
| Visual × Meter | 0.39; .764 | 0.36; .785 |
| Music × Meter | 6.86; < .001 | 1.52; .209 |
| Visual × Music × Meter | 0.44; .728 | 0.15; .929 |

**Supplementary Table 5.** Bonferroni-corrected p-values for the level-specific tests. Numerator $df = 1$ and denominator $df \approx 102$ for each test.

| Level | Visual p | Music p | Visual × Music p |
| --- | --- | --- | --- |
| C1 Beat/4 | 1.000 | .014 | 1.000 |
| C1 Beat/2 | .077 | .699 | 1.000 |
| C1 Beat | .638 | < .001 | 1.000 |
| C1 2 × beat | .080 | .350 | .258 |
| C2 Beat/4 | .860 | .012 | 1.000 |
| C2 Beat/2 | 1.000 | 1.000 | 1.000 |
| C2 Beat | .224 | .004 | 1.000 |
| C2 2 × beat | 1.000 | 1.000 | 1.000 |

Shapiro–Wilk tests of the factorial-model residuals yielded $W = 0.970$, $p < .001$ for component 1; $W = 0.955$, $p < .001$ for component 2. These diagnostics concern model residuals, not the marginal distribution of the dependent variable. Outcome transformations were retained from the established analysis (log RR, raw DET and raw spatial correlations); they were not selected to obtain significant condition effects.

#### *Statistical results for spatial coordination*

**Supplementary Table 6.** Type III factorial tests. Numerator $df = 3$ for effects containing Metric and 1 otherwise; denominator $df \approx 510$. P-values are not corrected across these factorial terms.

| Effect | Component 1 F; p | Component 2 F; p |
| --- | --- | --- |
| Visual | 4.93; .027 | 15.47; < .001 |
| Music | 0.56; .457 | 0.15; .702 |
| Meter | 20.89; < .001 | 111.29; < .001 |
| Visual × Music | 0.82; .365 | 0.71; .399 |
| Visual × Meter | 0.81; .489 | 0.53; .663 |
| Music × Meter | 0.12; .949 | 0.23; .878 |
| Visual × Music × Meter | 0.04; .988 | 0.18; .908 |

**Supplementary Table 7.** Bonferroni-corrected p-values for the level-specific tests. Numerator $df = 1$ and denominator $df \approx 102$ for each test.

| Level | Visual p | Music p | Visual × Music p |
| --- | --- | --- | --- |
| C1 Beat/4 | 1.000 | .686 | 1.000 |
| C1 Beat/2 | 1.000 | .959 | 1.000 |
| C1 Beat | < .001 | 1.000 | .537 |
| C1 2 × beat | .191 | 1.000 | 1.000 |
| C2 Beat/4 | .626 | 1.000 | 1.000 |
| C2 Beat/2 | .157 | 1.000 | 1.000 |
| C2 Beat | .033 | 1.000 | 1.000 |
| C2 2 × beat | < .001 | 1.000 | 1.000 |

Shapiro–Wilk tests of the factorial-model residuals yielded $W = 0.995$, $p = .071$ for component 1; $W = 0.993$, $p = .007$ for component 2. These diagnostics concern model residuals, not the marginal distribution of the dependent variable. Outcome transformations were retained from the established analysis (log RR, raw DET and raw spatial correlations); they were not selected to obtain significant condition effects. In the 35-dyad Fisher sensitivity analysis, each trial correlation was transformed with atanh before averaging. The component-1 Visual effect at beat remained significant, whereas the component-2 beat effect did not survive Bonferroni correction ($p = .0505$); its 2 × beat effect remained significant.

##### *Metric prominence*

To quantify the prominence of beat-related networks relative to the remaining frequency landscape, we used the MetricProminence function on the first component. For each participant and trial, component prominence at a requested metric level was divided by its mean prominence at nonmetric frequencies. The global measure used the mean over the available harmonic and subharmonic set with the same denominator. Theoretical levels were matched to the nearest sampled bins, with duplicate bins represented once; on the present grid, the 1/3-beat target maps to 3/8 beat.

Ratios were averaged across partners and then across retained trials within each dyad and condition. This measure describes individual network prominence averaged within a dyad, rather than coordination between partners. We tested Global, beat/4, beat/2, beat and 2 × beat separately using log prominence as the dependent variable, Visual contact and Musical input as fixed factors, and a random intercept for Dyad. Holm correction was applied across the five outcomes separately for each effect.

Visual contact increased prominence at beat/4 ($F(1,102) = 10.98$, Holm-corrected $p = .006$). No other effect survived correction. In particular, the uncorrected Visual effect at beat ($p = .047$) did not remain significant after correction ($p = .187$). Residual Shapiro–Wilk tests did not reject normality for these five models (all $p \geq .074$).

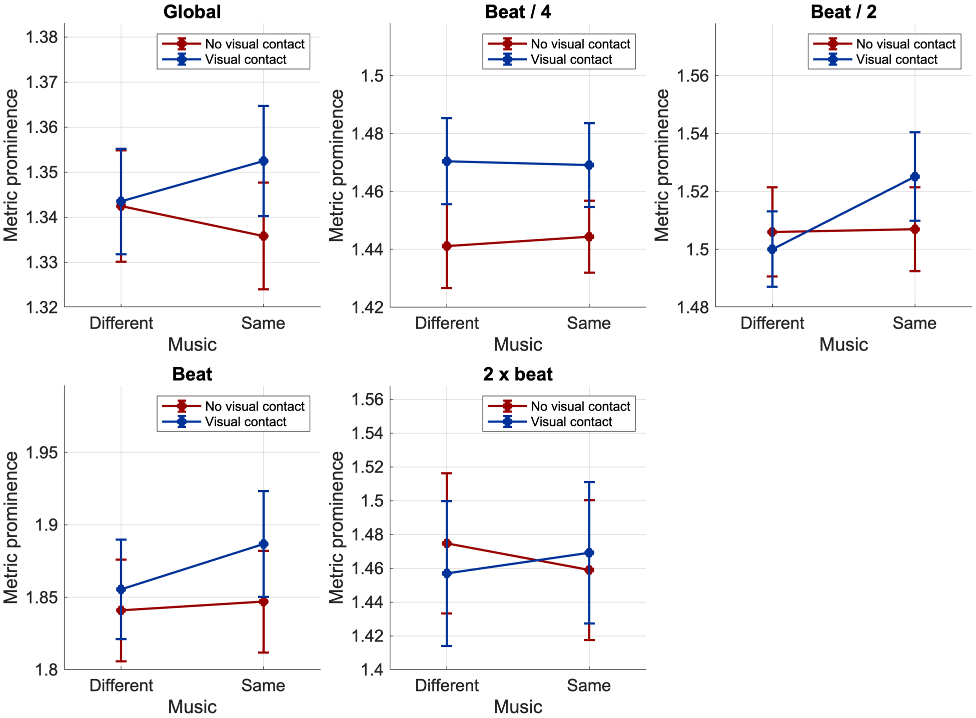


**Supplementary Figure 17. Global and level-specific metric prominence.** Points show arithmetic means of the original-scale ratios and error bars denote ± SEM across 35 dyads. Models used log-transformed ratios. Red and blue distinguish absence and presence of visual contact.

#### *Metric prominence statistical tests*

**Supplementary Table 8.** Complete metric-prominence tests, with correction across five outcomes separately for each effect.

| Outcome and effect | $F(1,102)$ | Holm $p$ |
| --- | --- | --- |
| Global / Visual | 3.45 | .198 |
| Global / Music | 0.06 | 1.000 |
| Global / Visual × Music | 2.56 | .562 |
| Beat/4 / Visual | 10.98 | .006 |
| Beat/4 / Music | 0.03 | 1.000 |
| Beat/4 / Visual × Music | 0.11 | .791 |
| Beat/2 / Visual | 0.50 | .966 |
| Beat/2 / Music | 2.04 | .782 |
| Beat/2 / Visual × Music | 1.66 | .791 |
| Beat / Visual | 4.06 | .187 |
| Beat / Music | 1.81 | .782 |
| Beat / Visual × Music | 0.79 | .791 |
| 2 × beat / Visual | 0.18 | .966 |
| 2 × beat / Music | 0.02 | 1.000 |
| 2 × beat / Visual × Music | 1.68 | .791 |

#### *Similarity between partner network landscapes*

We next asked whether the two partners expressed similar distributions of network prominence and dimensionality across rhythmic timescales. Within each trial, we correlated the partners’ first-component eigenvalue landscapes and, separately, their quadratic Rényi entropy landscapes across all 32 frequencies. Frequencies were aligned by each partner’s own beat multiple rather than absolute Hz. Thus, partners listening to different songs were compared at corresponding relative rhythmic levels without interpolation or re-estimation.

Signed correlations were Fisher-transformed before averaging across trials. The resulting dyad-by-condition values were tested in Visual-contact × Musical-input models with random intercepts for Dyad. Holm correction was applied across the two outcomes separately for each effect. For visualization, means and SEM bounds were transformed back to the correlation scale. The entropy outcome uses $H_2$, not effective dimensionality itself; correlation is not invariant to their nonlinear relationship.

Both Visual contact and shared Musical input increased landscape similarity. For component prominence, the Visual and Music effects were $F(1,102) = 14.84$ and $17.88$, respectively (both Holm-corrected $p < .001$). For entropy, the corresponding effects were $F(1,102) = 16.06$ and $21.82$ (both $p < .001$). Neither interaction was significant. Residual normality was rejected for both outcomes despite Fisher transformation (both Shapiro–Wilk $p < .001$), which limits reliance on the model-based p-values and should be retained as a qualification.

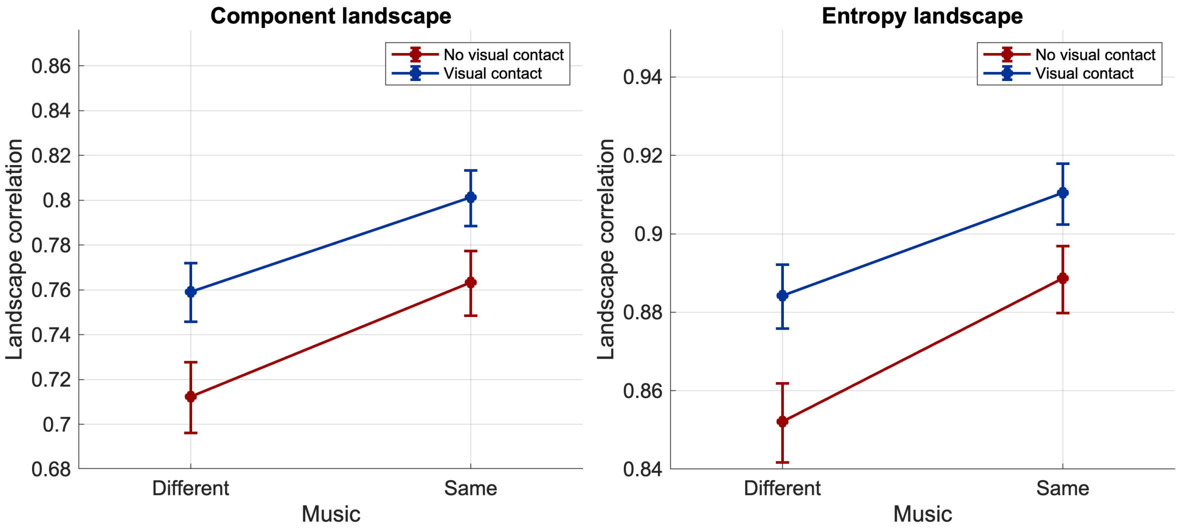


**Supplementary Figure 18. Between-partner landscape similarity.** Left: first-component normalized eigenvalue landscape. Right: quadratic Rényi entropy landscape. Means and SEM bounds were computed in Fisher-z space and back-transformed for display. All 35 dyads are included.

#### *Landscape similarity statistical tests*

**Supplementary Table 9.** Complete landscape-similarity tests, corrected across two outcomes separately for each effect.

| Outcome and effect | $F(1,102)$ | Holm $p$ |
| --- | --- | --- |
| Component / Visual | 14.84 | $< .001$ |
| Component / Music | 17.88 | $< .001$ |
| Component / Visual × Music | 0.01 | 1.000 |
| Entropy / Visual | 16.06 | $< .001$ |
| Entropy / Music | 21.82 | $< .001$ |
| Entropy / Visual × Music | 0.07 | 1.000 |

#### *Reproducibility of supplementary analyses*

All axis-only control estimates were generated independently for the 1,119 retained trials. Complete eigenspectra were retained for effective dimensionality. Compact covariance calculations were validated against the original time-domain implementations, including participant-specific widths, axis-only inputs and reconstructed gaps. No primary network estimates or RQA outputs were overwritten.

The supplementary MATLAB workflow generates the numerical controls and all figure panels. The main and supplementary R scripts generate the inferential models, diagnostics and condition summaries used here. The accompanying figure archive contains publication PNG and PDF copies, while the statistical archive preserves the complete factorial, polynomial and follow-up outputs. JRQA and historical 33-dyad comparisons are not included in this supplement.
